# Competition between two ancestral enzymes sets tRNA T-loop modification chemistry and tunes translation

**DOI:** 10.64898/2026.12.14.773942

**Authors:** Nicolas Robalin, Matias Montes, Upol Chowdhury, Eileen Wang, Josh Elias, Sarath Janga, Nicole M. Martinez

## Abstract

Transfer RNAs (tRNAs) that decode mRNA during protein synthesis are the most densely modified RNAs in the cell. Within this complex modification landscape lies an evolutionary dichotomy: the highly conserved uridine at position 54 is methylated to m^5^U in bacteria while pseudouridylated to Ψ in archaea. Humans represent a convergence point, having inherited enzymes from both ancestral lineages. However, the consequences of this dual inheritance and the functions of these modifications are largely unexplored. To address this, we depleted TRMT2A, the enzyme that installs m^5^U54, and profiled tRNAs using Nanopore, quantitative pseudouridine-sensitive tRNA sequencing, and mass spectrometry. We discovered that TRMT2A and the pseudouridine synthase PUS10 compete to modify the same uridine, setting m^5^U54 and Ψ54 occupancies that are tRNA-specific rather than ubiquitous as long assumed. The competition shapes the proteome in a codon-specific manner: codons decoded by m^5^U54-modified tRNAs are translated more efficiently than those decoded by Ψ54-modified tRNAs. This suggests the balance of the two enzymes may provide a tunable determinant of tRNA modification state across cell types. We find that PUS10-dependent Ψ55 represses m¹A58 in human cells, inverting the T-loop modification circuit defined in yeast. Together, our findings establish competition for distinct modifications at a single position as a novel epitranscriptomic mechanism of gene regulation and reveal that RNA modifications and their crosstalk circuits are neither static nor universal across domains of life.

## Introduction

Transfer RNAs (tRNAs) are the most densely and diversely modified RNAs in the cell, with over 100 chemically distinct modifications^1^. The diversity and abundance of tRNA modifications increase with organismal complexity; human tRNAs contain modifications absent from simpler model organisms, such as *E. coli* and *S. cerevisiae*^2^. These modifications play key roles in the structure^3^ and stability of tRNAs^4^ and in translation^5^ . This is underscored by the numerous diseases^6^ that arise from dysregulation of tRNA-modifying enzymes in humans, including cancer^7^, neurodevelopmental diseases^8^, and mitochondrial disorders^9^ .

The T-loop of tRNAs contains some of the most evolutionarily conserved modified positions known in RNA biology: 5-methyluridine at position 54 (m^5^U54), pseudouridine at position 55 (Ψ55) and 1-methyladenosine at position 58 (m^1^A58)^10^. The T-loop forms tertiary interactions with the D-loop to stabilize the elbow of the tRNA and the characteristic L-shape fold of tRNAs^11,12,13^. Insight on the regulation and function of T-loop modifications has come primarily from yeast and bacteria. The prevailing textbook view is that these modifications are ubiquitous and conserved across domains of life and tRNA modifications have been inferred in multicellular eukaryotes from evidence in microbes.

Evolution has imparted additional complexity to the tRNA T-loop. Eukaryotes inherited enzymes that modify position 54 from both ancestral lineages TRMT2A (bacterial) and PUS10 (archaeal) during eukaryogenesis^14,15^. Yeast retained only Trm2. In contrast, humans and other multicellular eukaryotes retained both ancestral enzymes that act on position 54. Human PUS10 has recently been shown to have Ψ54 activity in addition to canonical Ψ55 activity for some tRNAs^2,16,17^. This raises an evolutionary tension that remains to be resolved: two enzymes that modify the same position with mutually exclusive chemistries coexist in humans. Each tRNA may thus face a mutually exclusive choice at position 54, yet the outcome, determinants, and consequences for translation are unknown.

Recent work has begun to uncover the functions of m^5^U54. In *E. coli*, m^5^U54 deposited by TrmA enhances translation in a codon-specific manner^18^ and modulates ribosomal translocation^5^ of *in vitro* bacterial translation systems, implicating the modification in tRNA-ribosome interactions during elongation. Further, in S. cerevisiae, Trm2 loss affects sensitivity to antibiotics acting on translocation^5^ . In humans, TRMT2A depletion leads to mistranslation in reporter assays, suggesting a role in decoding accuracy^5,19^. However, the functions of m^5^U54 and TRMT2A in human tRNA metabolism and translation remain to be determined. Beyond being a defining feature of tRNAs and a fundamental aspect of biology, disruption of T-loop modifications is increasingly associated with human diseases. High expression of TRMT2A is predictive of recurrence risk in a subset of breast cancer patients^20–22^. TRMT2A has also been identified as a suppressor of polyQ-induced toxicity^23,24^, suggesting a possible role for m^5^U54-mediated impacts on translation in disease contexts. PUS10 also has been implicated as a regulator of innate immune response^25^.

Given the high density of modifications and the intricate relationship between modifications, sequence, and structure, the tRNA T-loop represents a prime candidate for studying coordinated modification circuits that tune the structure and functions of tRNAs in translation. Coordination of modifications of the T-loop involving TrmA (m^5^U54), Pus4 (Ψ55) and Trm6/Trm61 (m^1^A58) homologs has been reported^26,27^. In these cases, installation of one modification affects deposition of the next, suggesting an order of addition and coordination between these modifications. Given the increased complexity and evolutionary context of the T-loop machinery in humans it is possible that these circuits are wired differently across domains.

Quantifying T-loop modifications in individual tRNAs has been a major barrier to uncovering their dynamics, crosstalk and functions. This is an inherent consequence of the high density of modifications, some of which lead to truncations during reverse transcription (RT) and others that are RT-silent. Most detection methods use chemical labeling of specific modifications and cannot report on multiple modifications on the same molecule at the same time^28^. Recent work, however, has used ultraprocessive reverse transcriptases, which misincorporate but read through natural and chemically labeled RNA modifications to allow full-length tRNA sequencing^29,30^ . Additionally, Nanopore direct tRNA sequencing allows detection of RNA modifications as deviations in ionic current and basecalling, and in principle can report on diverse modifications simultaneously on the same molecule^2,27,31–33^. Despite these advances, m^5^U54 has not been benchmarked or readily detected by any of these sequencing approaches that resolve individual tRNAs.

Here we depleted TRMT2A in human cells and leveraged Nanopore direct RNA sequencing to benchmark detection of m^5^U and pseudouridine in the T-loop with synthetic standards. We also combine chemical labeling of pseudouridines^2^ with tRNA cDNA sequencing^30^ as an orthogonal approach for pseudouridine quantification. We discovered that TRMT2A and PUS10 unexpectedly compete for modification of the same position with either m^5^U54 or Ψ54. We find that some tRNAs have just one modification or the other while some are set by competition between the enzymes. Using proteomics and translation reporters we find that m^5^U54 promotes codon-specific translation and that Ψ54 cannot fully compensate for m^5^U54. We further find Ψ55 represses m^1^A58 in human tRNAs, opposite the stimulatory relationship described in yeast, demonstrating that the T-loop modification is rewired and not broadly conserved across eukaryotes. Altogether, our results reveal that one of the most conserved positions in the tRNA T-loop is not ubiquitous and is instead set by competition between two ancestral RNA modifying enzymes, and that the chemistry that wins shapes how tRNAs are decoded.

## Results

### Direct RNA sequencing reveals that m⁵U54 is tRNA-specific and sub-stoichiometric

Whether individual tRNAs are uniformly and stoichiometrically modified with m^5^U54 has not been possible to address with previous approaches^34,35^. tRNAs isoacceptors have distinct anticodons, while tRNA isodecoders have the same anticodon but variations in sequence elsewhere. To systematically interrogate m^5^U54 at specific tRNA isoacceptors across the human transcriptome, we performed Nanopore direct tRNA sequencing in HeLa cells^27,31,32^.

The suitability of Nanopore direct RNA sequencing to specifically detect m^5^U in human RNAs has not been established. We previously benchmarked the use of synthetic standards and genetic controls for detection of pseudouridines installed by pseudouridine synthases using Nanopore direct RNA sequencing^36^ . To benchmark this strategy for m^5^U, we first generated synthetic standards that contain m^5^U or uridine in the three main T-loop contexts present in tRNAs (Supplemental Fig.1A). Sequencing of these standards using Nanopore direct RNA sequencing demonstrated that m^5^U presents as basecalling errors or mismatches at position 54 and position 55 and is influenced by sequence context, with AGUUC and GGUUC producing the most robust miscall signals. These results suggested that mismatches could potentially be used to detect relative differences in m^5^U stoichiometry (fraction of molecules containing m^5^U at a position).

We then generated a HeLa TRMT2A knockout (KO) line using CRISPR/Cas9 (Figure 1A) and a stable HeLa TRMT2A shRNA-mediated knockdown (KD) cell line (∼50% protein reduction) (Figure 1B). We isolated RNA from both cell lines and performed bulk nucleoside mass spectrometry to confirm loss of m^5^U in total RNA samples and tRNA-enriched fractions. As expected^34,37^, the TRMT2A KO cells showed complete loss of m^5^U in both total RNA and tRNA-enriched fractions (Figure 1A), and the TRMT2A KD cells were depleted of m^5^U by ∼50% proportional to the level of TRMT2A protein depletion (Figure 1B). These results establish a dose-dependent relationship between TRMT2A protein levels and global m^5^U abundance, validating our genetic tools.

**Figure 1.**
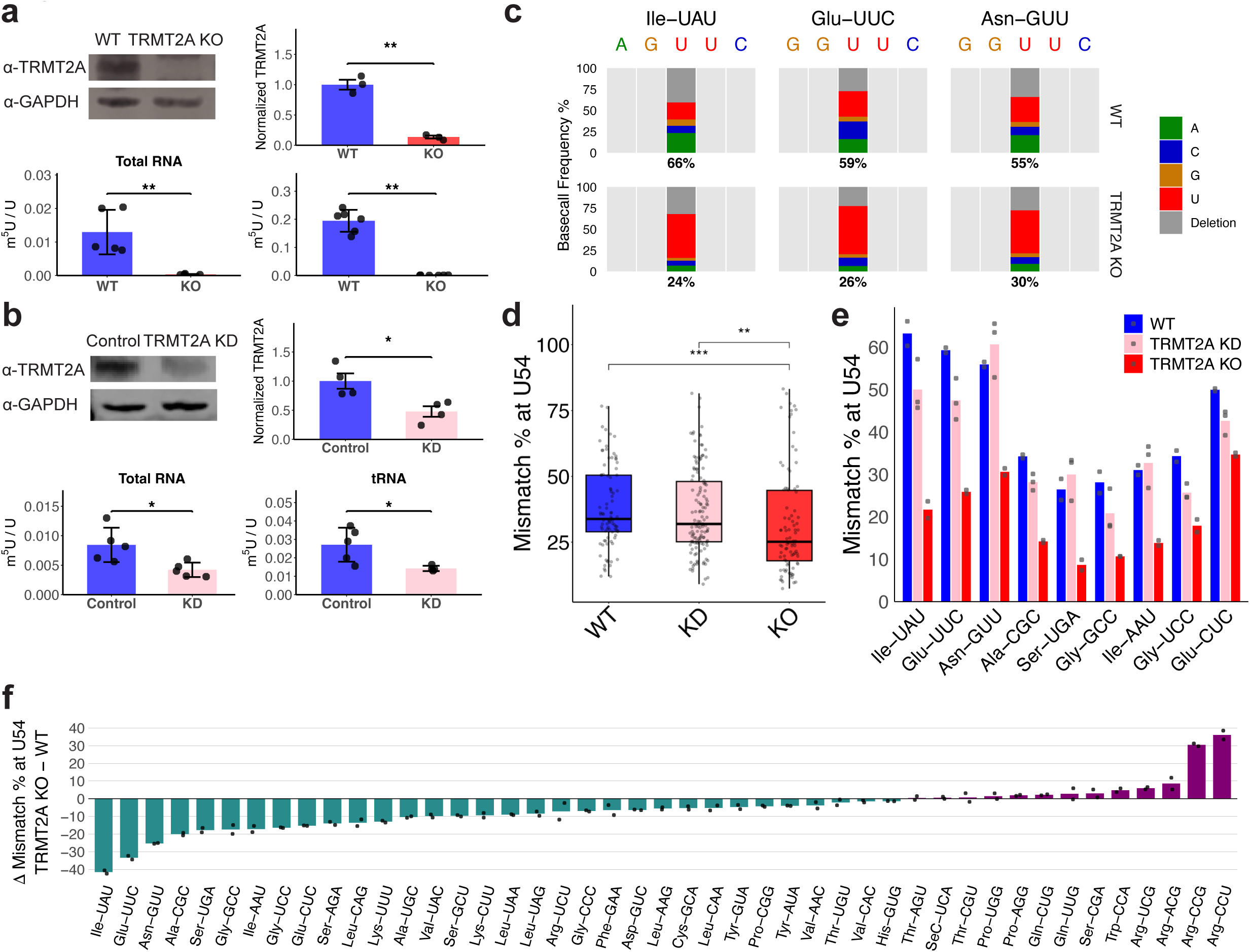
Direct RNA sequencing reveals that m⁵U54 is tRNA-specific and sub-stoichiometric. (A) Western blot of HeLa TRMT2A knockout (KO) cell line probed with antibodies against TRMT2A and GAPDH as a loading control. Left: graphical quantification of TRMT2A expression levels. Right: m⁵U:U ratios following TRMT2A reduction, measured by bulk nucleoside digest QQQ LC-MS/MS. Total RNA and column-enriched tRNA were analysed independently. Data are presented as mean ± s.d. (n ≥ 4 biological replicates); P values were derived from a Wilcoxon test. (B) Western blot of HeLa dox-inducible shRNA mediated knockdown (KD) cell line probed with antibodies against TRMT2A and GAPDH as a loading control. Left: graphical quantification of TRMT2A expression levels. Right: m⁵U:U ratios following TRMT2A reduction, measured by bulk nucleoside digest QQQ LC-MS/MS. Total RNA and column-enriched tRNA were analysed independently. Data are presented as mean ± s.d. (n ≥ 4 biological replicates); P values were derived from a Wilcoxon test. (C) Basecall frequency in Nanopore Direct tRNA Reads of m^5^U T-loop motif in representative tRNAs. (D) Global mismatch percentage at U54 from direct RNA Nanopore sequencing across tRNAs in HeLa WT, TRMT2A KD and TRMT2A KO cells. Each point represents the average mismatch percentage of an individual tRNA isoacceptor (n ≥ 2 biological replicates). Mismatch % = ((A+G+C reads)/(A+G+C+U reads))*100 (E) Mismatch percentage at U54 in representative tRNAs from HeLa wild type (WT), TRMT2A KD and TRMT2A KO cells (n ≥ 2 biological replicates). (F) Change in Nanopore Direct RNA Mismatch % at U54 across tRNA in HeLa WT vs TRMT2A KO (n=2 biological replicates).

TRMT2A KO and KD HeLa cells exhibited significantly reduced growth rates compared to wild type (WT) cells, as indicated by cell viability measurements over 5 days (Supplemental Figure 1B). This contrasts with results from bacteria and yeast where TrmA^18,38^ and Trm2^5^ depletion lead to impacts in competitive growth or growth under stress respectively, but not under normal growth conditions.

Having confirmed global depletion of m^5^U by mass spectrometry, we performed Nanopore direct tRNA sequencing on tRNAs from WT, TRMT2A KO, and TRMT2A KD cells. We then examined mismatches at U54 across all tRNA isoacceptors. TRMT2A depletion led to a substantial decrease in mismatches at position 54 in several tRNAs, including Ile-UAU, Glu-UUC, Asn-GUU (Figure 1C). Globally, we saw a high degree of mismatches at position 54 across isoacceptors that decreased with TRMT2A levels in a dose-dependent manner (Figure 1D-1E). We settled on mismatch percentage as our metric for m^5^U detection because m^5^U-containing synthetic standards produced A, G, and C mismatches, and these mismatches decreased at position 54 in the T-loop context of endogenous tRNAs upon TRMT2A KD and KO (Supplemental Figure 1A, 1C-D, Supplemental Table 1). The majority of tRNAs (∼70%), displayed a reduction in mismatch percentage at U54 upon reduction of m^5^U, while others remained largely unchanged (Figure 1F). Strikingly, we observed several tRNAs (e.g. Arg-CCU, Arg-CCG, Arg-AGG) that have increased mismatch percentage upon TRMT2A depletion, despite a complete loss of m^5^U in the TRMT2A KO cells (Figure 1A), suggesting a gain of a different modification. The large reduction in U54 mismatch percentage upon TRMT2A depletion in certain tRNAs (e.g., Ile-UAU) suggests that these tRNAs normally carry high stoichiometry of m^5^U. Further, these results indicate that individual tRNAs may vary in their relative stoichiometries since tRNAs in the same T-loop sequence contexts exhibit different mismatch percentage (Supplemental Figure 1E).

Together, these results establish Nanopore direct RNA sequencing as a method for detecting m^5^U in individual human tRNAs and reveal that m^5^U54 is tRNA-specific and sub-stoichiometric rather than uniform across isoacceptors directly addressing a question inaccessible to previous approaches.

### m⁵U is replaced by Ψ upon TRMT2A depletion

Motivated by the unexpected observation that certain tRNAs showed increased mismatches by Nanopore direct tRNA sequencing upon TRMT2A depletion (e.g.. Arg-CCU, Arg-CCG, Arg-ACG) (Figure 1F), we set out to investigate whether this signal might reflect a gain of pseudouridine at U54^16^. To specifically quantify pseudouridine, we adapted modification-induced misincorporation tRNA sequencing (mim-tRNA-seq)^30,39^ to include chemical labeling of pseudouridine with 2-bromoacrylamide (BAC) prior to reverse transcription, which induces a characteristic U-to-C mismatch in the cDNA during reverse transcription^40^. This method circumvents the limitation of traditional bisulfite labeling of pseudouridine^41,42^, in which a pseudouridine cannot be unambiguously assigned to a specific position within a stretch of consecutive uridines, as in the case of T-loop positions 54 and 55. To quantify pseudouridine stoichiometry at U54 from the U-to-C mismatch data, we included the synthetic oligos containing the three T-loop U54 sequence motifs at varying stoichiometries. This allowed us to generate calibration curves to estimate Ψ54 stoichiometry (Supplemental Figure 2A, Supplemental Table 2). We detected most of the known pseudouridines in tRNAs by performing BAC-mim-tRNA-seq on WT cells and analyzing U-to-C mismatches (Supplemental Figure 2C). Of the pseudouridine sites previously identified in nuclear tRNAs by BACS^2^, 76% (129/170) were also detected by BAC-mim-tRNA-seq with a U-to-C mismatch of ≥5%, confirming the robustness of the approach.

BAC-mim-tRNA-seq revealed a significant increase in Ψ54 stoichiometry upon TRMT2A depletion, in 6 out of 46 tRNA isoacceptors (Figure 2A, Supplemental Table 3). tRNA modification differences were called as significantly changed if they had ≥50 reads coverage in both conditions, showed a biologically meaningful effect (fold change >1.5 or an absolute difference >5 percentage points), and reached statistical significance (Welch’s t-test p < 0.05) across replicates. This modification switch from m^5^U to Ψ was more evident at the isodecoder level, with the stoichiometry of Ψ54 significantly increasing upon TRMT2A depletion in 20 isodecoders. This increase was consistent across two distinct contexts: first, globally across tRNAs with Ψ54 in WT cells, the stoichiometry of Ψ54 increased further; second, several tRNAs that entirely lacked Ψ54 in WT cells gained this modification upon TRMT2A depletion (Figure 2A). Several tRNAs at the isoacceptor and isodecoder level went from no detectable pseudouridylation to stoichiometric pseudouridylation upon TRMT2A depletion (Arg-CCG at the isoacceptor level and Arg-CCG-2, Arg-CCU-4, Ser-CGA-3, and Thr-UGU-3 at the isodecoder level) (Figure 2A). tRNAs with high stoichiometry of pseudouridylation in TRMT2A KO cells included those with increased Nanopore direct RNA mismatch percentage upon depletion of TRMT2A (e.g., Arg-CCU, Arg-CCG, Arg-ACG). Other tRNAs have unchanged Ψ54 in WT and TRMT2A KO cells and do not exhibit modification switching (e.g., Ile-UAU, Pro-CGG). Pseudouridine abundance by BAC-mim-tRNA-seq correlated highly with Nanopore mismatch percentage at U54 after TRMT2A depletion (Figure 2B, Supplemental Figure 2B), indicating the bulk of remaining Nanopore mismatches in the TRMT2A KO cells at U54 were likely due to Ψ54.

**Figure 2.**
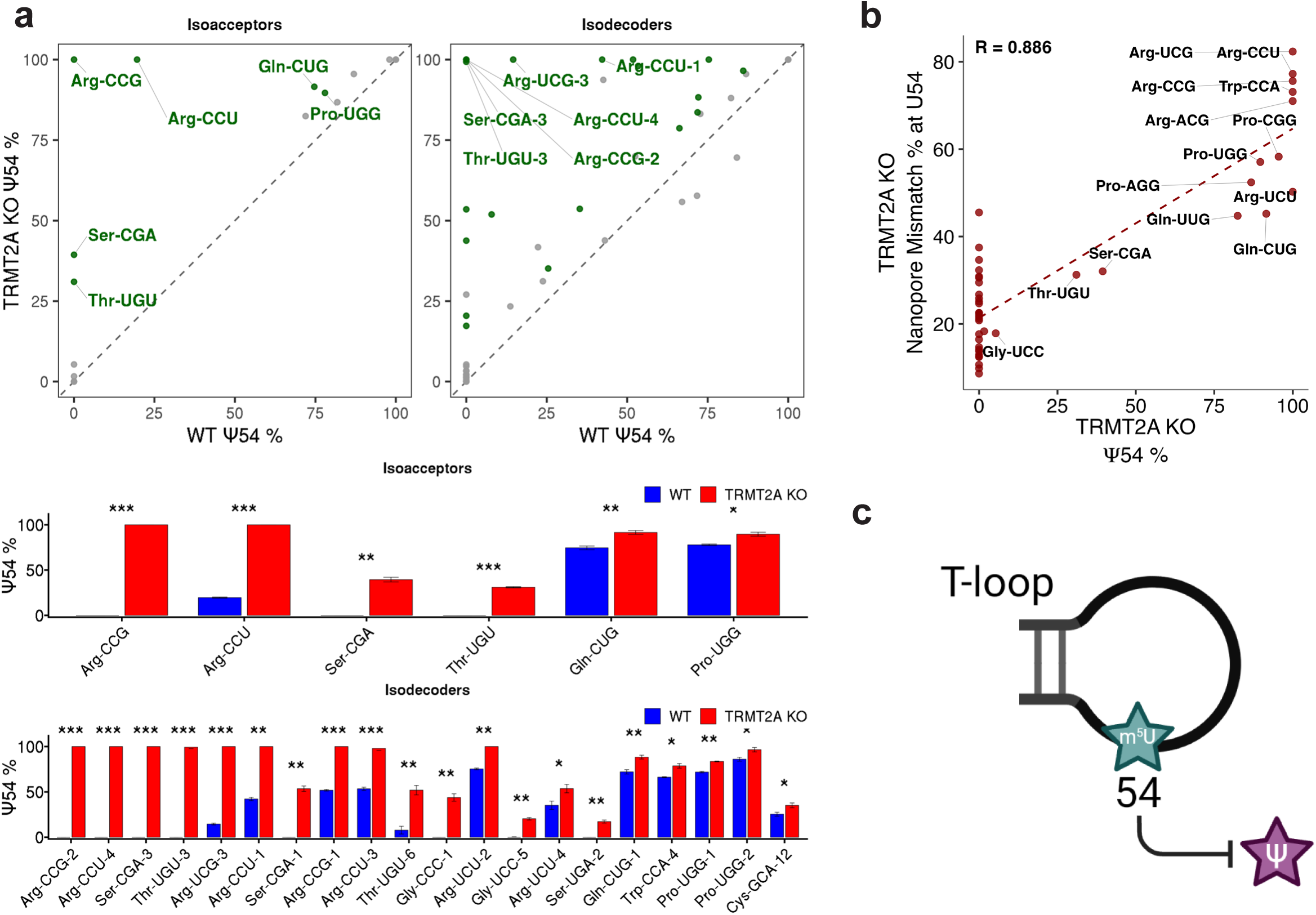
m5U is replaced by Ψ upon TRMT2A depletion. (A) Top: Ψ54 stoichiometry derived from BAC-treated mim-tRNA-seq libraries, comparing HeLa WT to TRMT2A KO using the derived Ψ stoichiometry at the U54 position (n = 3 biological replicates). Statistically significant tRNAs are coloured. Bottom: paired representation of statistically significant changes in Ψ54 stoichiometry in tRNA isoacceptors and isodecoders. Data are presented as mean ± s.e.m. (B) Nanopore Direct RNA mismatch percentage (n = 2 biological replicates) versus pseudouridine stoichiometry (n = 3 biological replicates) at U54 in HeLa TRMT2A KO tRNA isoacceptors. (C) Schematic representation of the relationship between m⁵U and Ψ at position 54.

Together, these results reveal that m⁵U54 is replaced by Ψ54 in a subset of tRNAs upon TRMT2A depletion (Figure 2C), raising the question of which pseudouridine synthase installs this modification.

### TRMT2A and PUS10 compete to modify U54

PUS10 was recently shown to pseudouridylate Ψ54 in addition to Ψ55 in human tRNAs^2,16,17^. We therefore hypothesized that TRMT2A competes with PUS10 for modification of U54. To test this, we generated stable PUS10 knockdown cell lines in both WT and TRMT2A KO backgrounds (Supplemental Figure 3A) and performed BAC-mim-tRNA-seq. Critically, the TRMT2A KO/PUS10 KD showed substantial loss of Ψ54 in comparison to the single TRMT2A KO (Figure 3A). This reduction at Ψ54 was seen in PUS10 KD cells in both WT and TRMT2A KO backgrounds (Figure 3B, Supplemental Table 3). We thus determined that the Ψ54 increase upon TRMT2A loss is due to PUS10 enzymatic activity and that TRMT2A and PUS10 compete to modify U54 to m^5^U or Ψ.

**Figure 3.**
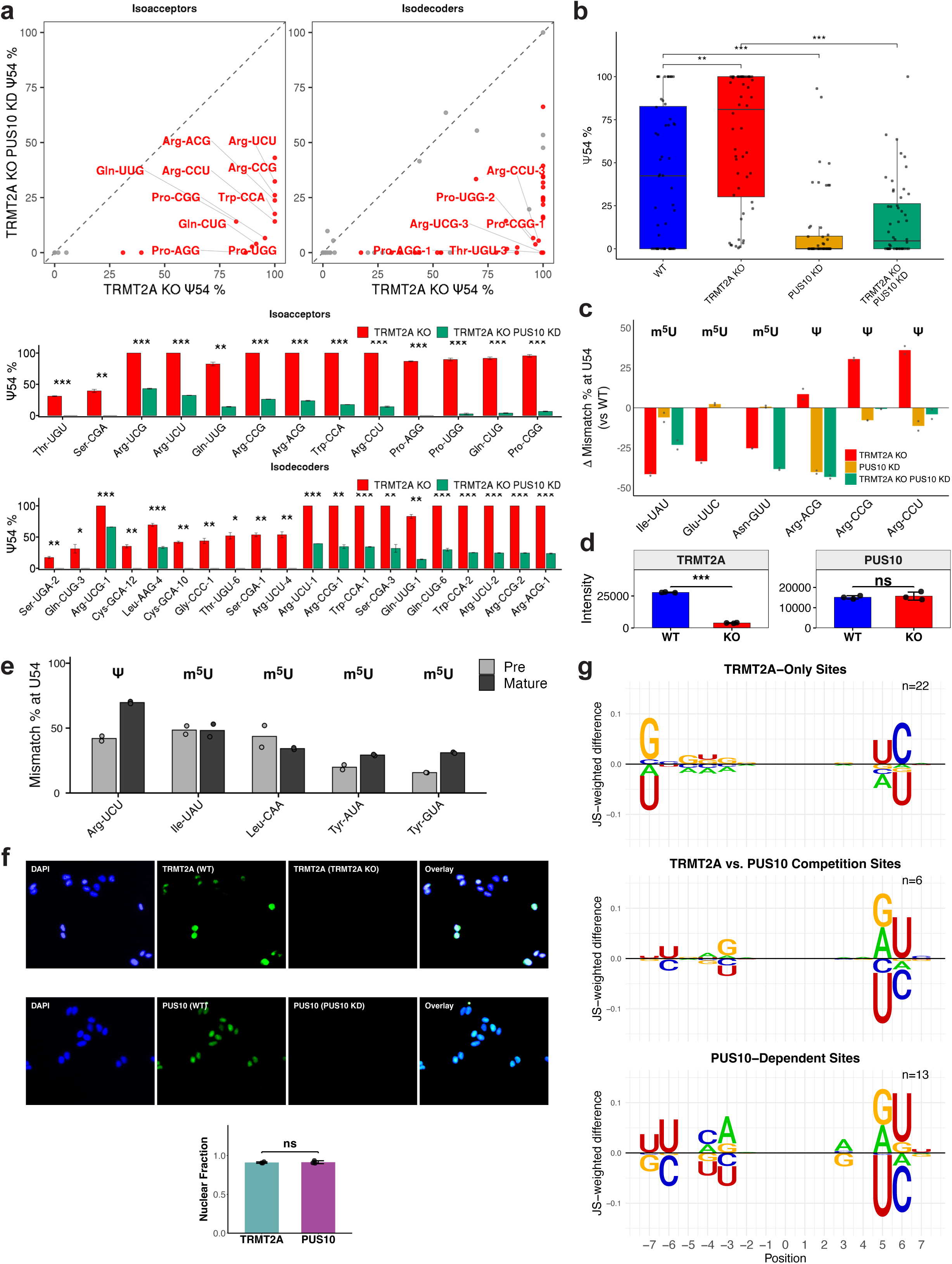
TRMT2A and PUS10 compete to modify U54. (A) Top: Ψ54 stoichiometry derived from BAC-treated mim-tRNA-seq libraries, comparing HeLa TRMT2A KO to TRMT2A KO/PUS10 KD using the derived Ψ stoichiometry at the U54 position (n = 3 biological replicates). Statistically significant tRNAs are coloured. Bottom: paired representation of statistically significant changes in Ψ54 stoichiometry in specific tRNAs. Data are presented as mean ± s.e.m. (B) Global Ψ54 stoichiometry across tRNAs derived from BAC-treated mim-tRNA-seq libraries inHeLa WT, TRMT2A KO, PUS10 KD and TRMT2A KO/PUS10 KD cells. Each point represents the average pseudouridine percentage of an individual tRNA isoacceptor (n = 3 biological replicates). (C) Delta mismatch percentage at U54 in a subset of tRNAs from HeLa wild type (WT), TRMT2A KO (KO), PUS10 KD, and TRMT2A KO/PUS10 KD Nanopore direct tRNA sequencing (n= 2 biological replicates). (D) Proteomic spectral counts for PUS10 and TRMT2A in HeLa WT and TRMT2A KO cells (n = 3 biological replicates). Data are presented as mean ± s.d. Statistics were calculated using Welch’s two-sample t-test. (E) Mismatch frequency at T-loop modification sites in pre-tRNAs vs. mature tRNAs by Nanopore direct-tRNA sequencing. Per-position mismatch percentage at m⁵U54 and Ψ54, for five intron-containing tRNA isoacceptors (Arg-UCU, Ile-UAU, Leu-CAA, Tyr-AUA, Tyr-GUA) in HeLa WT cells. For each isoacceptor, mismatch frequency is compared between the intron-retaining pre-tRNA (light grey) and the spliced, mature tRNA (dark grey) (n = 2 biological replicates). (F) Representative images of immunofluorescence (IF) staining with antibodies against TRMT2A and PUS10 and DAPI staining of nuclei (top). Nuclear fraction of TRMT2A and PUS10 in WT cells, quantified as background-subtracted FITC signal within DAPI-segmented nuclei divided by total signal per image (bars, mean; error bars, SD; n = 3 biological replicates; unpaired two-tailed Welch’s *t*-test) (bottom). (G) Differential sequence logo of: TRMT2A-only tRNAs (top), TRMT2A versus PUS10 competition sites (middle) and PUS10-dependent sites (bottom). TRMT2A-only sites defined as ≤-5 delta mismatch % in Nanopore direct RNA data and no pseudouridine detected in any condition by BAC-mim-tRNA-seq. TRMT2A vs. PUS10 competition sites are defined as any U54 position with a statistically significant increase in Ψ54 % upon TRMT2A KO. PUS10-dependent sites are defined as any U54 position with a statistically significant decrease in Ψ54 % upon PUS10 KD in either WT or TRMT2A KO background.

To confirm our earlier hypothesis that the increased direct RNA basecall mismatches at U54 in some tRNAs (e.g. Arg-ACG, Arg-CCG, and Arg-CCU) upon loss of m⁵U54 (Figure 1F) reflected a gain of Ψ54, we performed Nanopore direct RNA sequencing on our PUS10 KD cell lines. We reasoned that depleting the enzyme that installs Ψ54 should abolish signal from Ψ54. Indeed, Nanopore direct RNA sequencing of PUS10 KD and TRMT2A KO/PUS10 KD cells revealed that Ψ54-containing tRNAs underwent large reductions in mismatches upon PUS10 KD in WT background and reversed the TRMT2A KO–associated mismatch increases at U54 in TRMT2A KO background for Arg-ACG, Arg-CCG, and Arg-CCU (Figure 3C) as confirmed by BAC-mim-tRNA-seq (Figure 1A-B). Conversely, sites we had attributed to loss of m^5^U in the TRMT2A KO (Ile-UAU, Glu-UUC, and Asn-GUU) were largely unaffected by PUS10 KD, supporting their assignment as m^5^U. Finally, the TRMT2A KO/PUS10 KD double-depletion line showed the most pronounced global reduction in mismatches across all tRNAs, indicating that m^5^U54 and/or Ψ are the main contributors to the mismatch signal in the Nanopore data (Supplemental Figure 3B, Supplemental Table 4).

We next investigated possible determinants of TRMT2A and PUS10 competition outcomes. Knockout of TRMT2A does not alter PUS10 protein abundance (Figure 3D), ruling out indirect changes in PUS10 expression as a source of observed increase in Ψ54. We parsed our Nanopore direct tRNA sequencing reads into intron-containing pre-tRNA or mature tRNA reads and find that both m^5^U54 and Ψ54 are detected in the pre-tRNAs (Figure 3E, Supplemental Figure 3C). These results place the activities of TRMT2A and PUS10 on pre-tRNA and in the nucleus. We find that both TRMT2A and PUS10 localize primarily to the nucleus (90%) by immunofluorescence-based detection in WT that is abolished in TRMT2A KO cells and PUS10 KD cells. These results place the competition during nuclear tRNA modification, consistent with the possibility of direct competition for substrates (Figure 3F, Supplemental Figure 3D).

We next asked whether specific sequence features distinguish PUS10 sites, TRMT2A sites, and sites of active competition between the two enzymes (Figure 3G, Supplemental Figure 2D). tRNAs containing only TRMT2A-mediated m⁵U54 showed enrichment of G and depletion U at position −7, enrichment of U at +5, and enrichment of C with depletion of U at +6. In contrast, PUS10-dependent Ψ54 sites displayed the opposite preference at these positions: U at −7, purines at +5, and U at +6 consistent with prior reports^2^ . The competition set, showed the same PUS10 preference at +5 and +6 but relaxed preference at -7. Together, these results nominate opposite preferences at −7, +5, and +6 as candidate determinants of TRMT2A versus PUS10 substrate specificity.

### Loss of m⁵U54 remodels neighboring T-loop modifications in a tRNA-specific manner

Whether loss of m^5^U54 in human cells affects the installation of neighboring modifications remains unexplored. We therefore profiled other tRNA modifications in TRMT2A depleted cells to identify potential crosstalk dependent on the presence of m^5^U. In both our Nanopore direct RNA (Figure 4A, Supplemental Figure 1A-B, 1D) and BAC-mim-tRNA-seq (Figure 4B, Supplemental Figure 1C, 1E) data, most modification associated mismatch changes were concentrated in the T-loop; thus, we directed our analysis toward coordination of T-loop modifications, specifically Ψ55 and m^1^A58.

**Figure 4.**
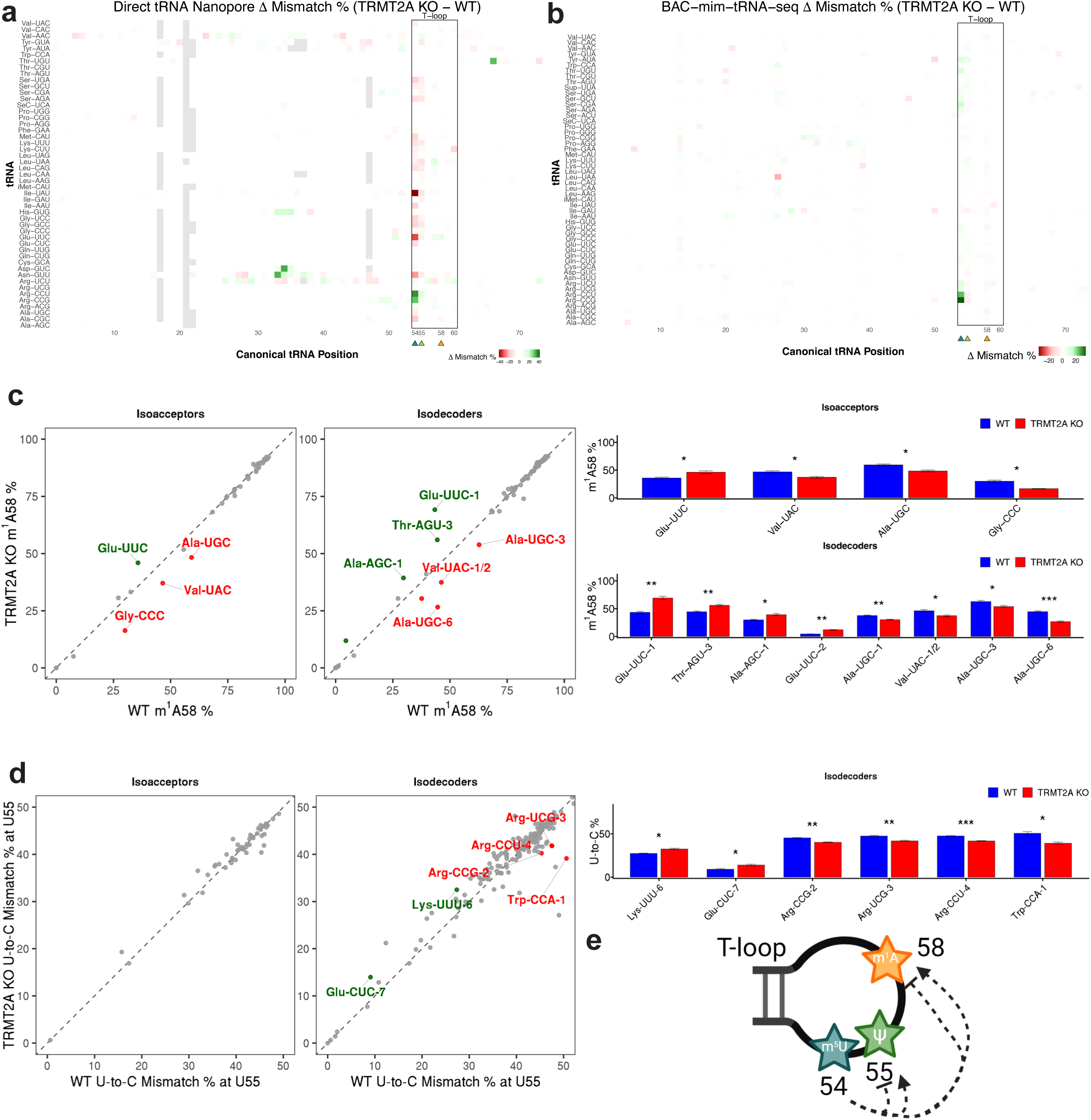
Loss of m⁵U54 remodels neighboring T-loop modifications in a tRNA-specific manner. (A) Changes in Nanopore direct RNA mismatch percentage across tRNAs in HeLa WT compared to HeLa TRMT2A KO (n = 2 biological replicates). Mismatch % = (non-canonical reads / (A + G + C + U reads)) × 100. (B) Changes in BAC-mim-tRNA-seq mismatch percentage across tRNAs in HeLa WT compared to HeLa TRMT2A KO (n = 3 biological replicates). Mismatch % = (non-canonical reads / (A + G + C + U reads)) × 100. (C) Relative m¹A58 levels in HeLa WT versus TRMT2A KO, measured using mim-tRNA-seq mismatch rates at the A58 position (n = 3 biological replicates). Left: statistically significant tRNAs are coloured. Right: paired representation of statistically significant changes in m¹A58 abundance in specific tRNAs. Data are presented as mean ± s.e.m. (D) Relative Ψ55 levels derived from BAC-treated mim-tRNA-seq libraries, comparing HeLa WT to TRMT2A KO, measured by U-to-C mismatch rate ((C reads / (U + C reads)) × 100) at the U55 position (n = 3 biological replicates). Left: statistically significant tRNAs are coloured. Right: paired representation of statistically significant changes in Ψ55 abundance in specific tRNAs. Data are presented as mean ± s.e.m. (E) Schematic representation of the coordination between T-loop modifications.

To investigate the impacts of loss of TRMT2A-dependent m^5^U54 on other modifications, we analyzed our mim-tRNA-seq datasets from WT and TRMT2A KO samples. Since mim-tRNA-seq relies on a processive reverse transcriptase that misincorporates at RT-stalling modifications during cDNA synthesis, it enables quantification of modifications^30^ including m^1^A. This analysis revealed context-dependent increases and decreases in relative m^1^A58 levels in eight tRNAs at the isodecoder level and four tRNAs at the isoacceptor level (Figure 4C). We also observed a selective sensitivity of m^1^A58 levels in certain tRNAs to m^5^U54 presence: while the vast majority of tRNAs had near-complete mismatch rates at m^1^A58 (∼100%), all tRNAs with m^1^A58 levels altered in TRMT2A KO cells had incomplete mismatch rates at m^1^A58 in WT cells to begin with (25-75%; Fig. 4C). This selective sensitivity exhibited by tRNAs with baseline sub-stoichiometric m^1^A58 suggests that m^5^U54 may impact m^1^A58 installation in tRNA species where methylation of A58 is already suboptimal.

We then investigated the other neighboring T-loop modification, Ψ55. To ask whether TRMT2A and m^5^U54 loss alters Ψ55 stoichiometry, we examined our BAC-mim-tRNA-seq that selectively labels pseudouridine with site-specific resolution (Supplemental Figure 4E). Significant changes in mismatch rates at Ψ55 were only observed in six isodecoders. Similar to what we observed with m^1^A58, U-to-C mismatches at Ψ55 either decreased or increased depending on the specific tRNA (Figure 4D). Collectively, these results demonstrate that TRMT2A influences the T-loop modification network, impacting Ψ55 and m^1^A58 stoichiometries in a tRNA-context-dependent fashion (Figure 4E).

### PUS10-mediated Ψ55 represses m^1^A58 deposition in human tRNAs

Having established that TRMT2A loss remodels neighboring T-loop modifications, we next asked whether loss of PUS10-mediated Ψ54 and/or Ψ55 similarly affects T-loop modifications. To address this, we examined mismatch changes at A58 in our BAC-mim-tRNA-seq data. PUS10 is redundant with TRUB1 for Ψ55 modification^2,42^ thus we see partial loss of Ψ55. In our PUS10 KD, we observed a global increase in m^1^A58 proportional to the loss of Ψ55 (Figure 5A, Supplemental Table 5). Loss of Ψ55 was highly correlated with increases in m^1^A58 in PUS10 KD compared to WT cells (R=-0.676) (Figure 5B, Supplemental Table 5) and TRMT2A KO PUS10 KD compared to TRMT2A KO cells (R=-0.687) (Supplemental Figure 5B, Supplemental Table 5). This correlation was specific to Ψ55, as no correlation was observed between Ψ54 and m^1^A58 (Figure 5C, Supplemental Figure 5C, Supplemental Table 5) providing further support for Ψ55-mediated repression of m^1^A58 installation. We observed an almost identical global increase in m^1^A58 in TRMT2A KO/PUS10 KD cells (Supplemental Figure 5A, Supplemental Table 5), indicating that this phenotype is attributable to PUS10-dependent pseudouridylation rather than to loss of m^5^U54 or Ψ54.

**Figure 5.**
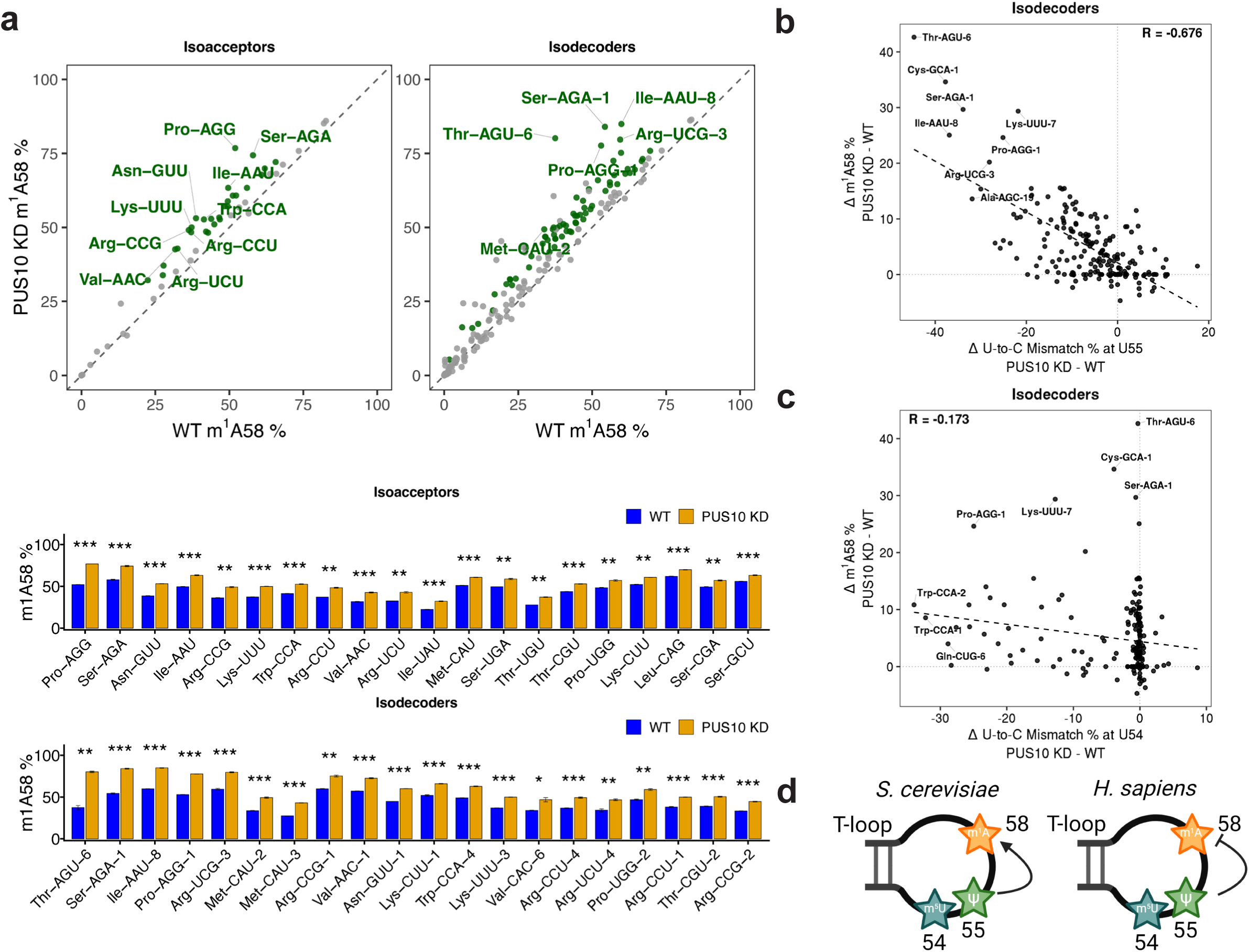
PUS10-mediated Ψ55 represses m^1^A58 deposition in human tRNAs. (A) Relative m¹A58 levels in HeLa WT versus PUS10 KD, measured using mim-tRNA-seq mismatch rates at the A58 position (n = 3 biological replicates). Top: statistically significant tRNAs are colored. Bottom: paired representation of statistically significant changes in m¹A58 abundance in specific tRNAs; only the top 20 largest changes in isodecoders are displayed for clarity. Data are presented as mean ± s.e.m. (B) Correlation between the change in Ψ55 and m¹A58 signal across tRNA isodecoders in HeLa WT versus PUS10 KD (top) and TRMT2A KO versus TRMT2A KO/PUS10 KD (bottom). (C) Correlation between the change in signal for Ψ54 and m¹A58 across tRNA isodecoders in HeLa WT versus PUS10 KD (top) and TRMT2A KO versus TRMT2A KO/PUS10 KD (bottom). (D) Schematic representation of the differences in the modification circuit between S. cerevisiae and H. sapiens.

### Ψ and m^5^U deposition at U54 tunes codon-specific translation

Having demonstrated that depletion of TRMT2A and PUS10 alters modification of U54 and leads to coordinated modification circuits in the tRNA T-loop, we next investigated the functional consequences for the tRNA pool and mRNA translation.

To first determine the impact of loss of TRMT2A on tRNA abundance and charging in human cells, we analyzed our mim-tRNA-seq datasets in HeLa WT and TRMT2A KO cells. Mim-tRNA-seq allows for the quantification of tRNAs and charging fractions by use of periodate oxidation labeling of uncharged tRNAs. Consistent with observations in mutants of the *E. coli* ortholog *trmA*^18^, loss of TRMT2A did not lead to significant changes in tRNA abundance at the isoacceptor level based on analysis of mim-tRNA-seq (Figure 6A, Supplemental Table 6A) and Nanopore direct RNA sequencing (Supplemental Figure 6A). We did observe modest but significant decreases in the levels of a few specific isodecoders (e.g. Val-TAC-4, Thr-AGT-3, Leu-TAA-2) (Supplemental Figure 6B, Supplemental Table 6B). Conversely, knockout of TRMT2A did not result in global charging defects (Figure 6B, Supplemental Table 7A), though one tRNA isodecoder Ala-UGC-6 had a reduction in charging (Supplemental Figure 6C, Supplemental Table 7B). These results indicate that TRMT2A has limited impacts on the charging and abundance of specific tRNA isodecoders and does not broadly alter tRNA abundances or global aminoacylation, consistent with observations in the bacterial ortholog, *trmA*^18^.

**Figure 6.**
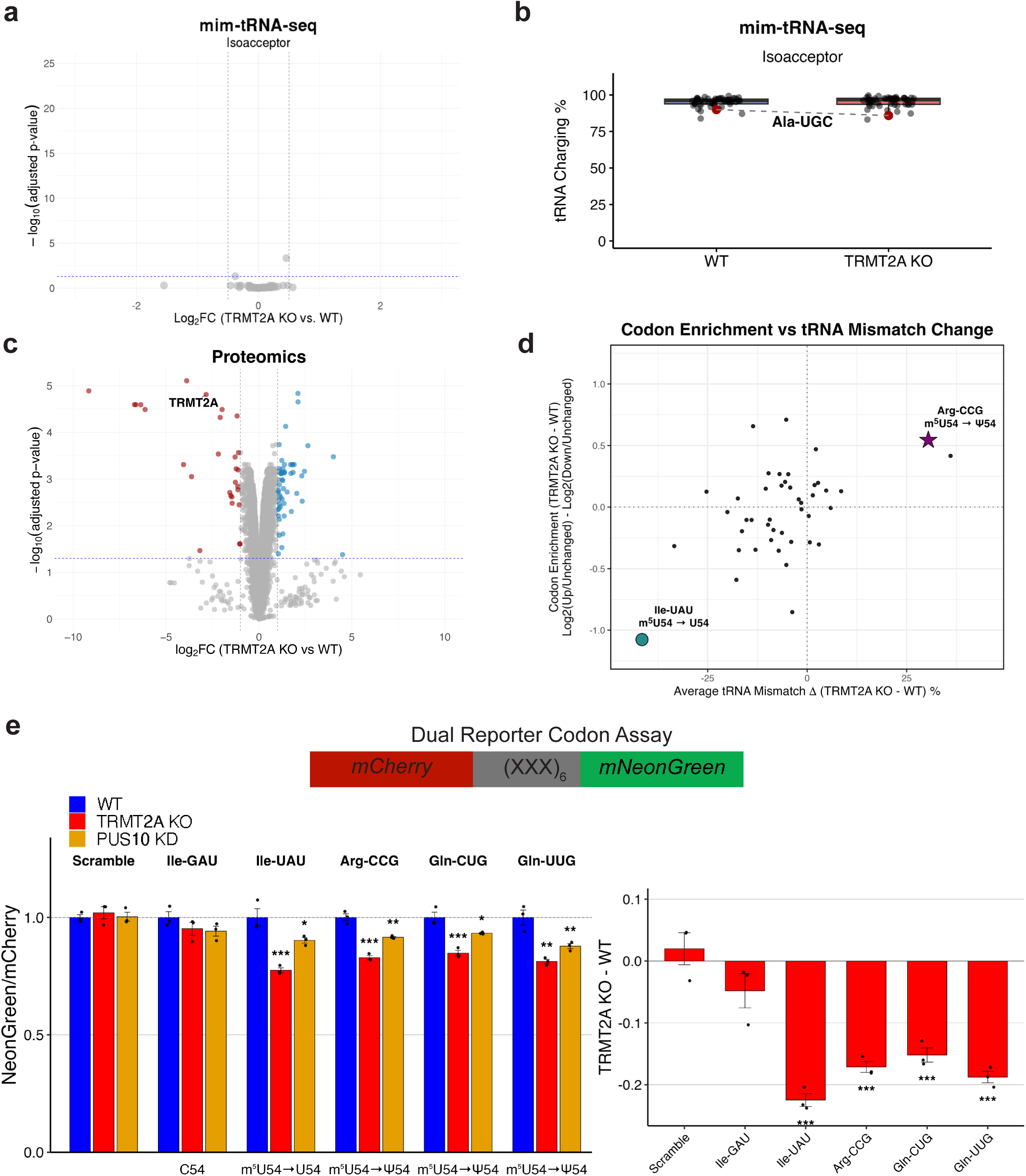
Ψ and m^5^U deposition at U54 tunes codon specific translation. (A) Log₂ fold change in tRNA levels between HeLa WT and TRMT2A KO cells (n = 3 biological replicates), measured by mim-tRNA-seq at the isoacceptor level. Differential abundance was determined using DESeq2 on read counts. (B) Global tRNA charging % measured by mim-tRNA-seq across tRNA isoacceptor in HeLa WT and TRMT2A KO cells. Each point represents the average charging percentage of an individual tRNA isoacceptor (n = 3 biological replicates). (C) Log₂ fold change in protein intensities between HeLa WT and TRMT2A KO cells (n = 3 biological replicates), measured by mass spectrometry. Differential abundance was determined using limma on protein intensities. (D) Relative codon usage difference ((log₂ fold change of a codon in upregulated proteins / background) − (log₂ fold change of a codon in downregulated proteins / background)) in HeLa WT versus TRMT2A KO (n = 3 biological replicates) plotted against the change in Nanopore direct RNA mismatch percentage at U54 across tRNAs in HeLa WT versus TRMT2A KO (n = 2 biological replicates). (E) Dual-fluorescence reporter assay with 6-codon repeats to assess codon-specific effects on translation (n = 3 biological replicates) in HeLa WT, TRMT2A KO, and PUS10 KD cells. Left: all genotypes. Right: differential translation between TRMT2A KO and WT.

Alterations to the tRNA modification landscape have been shown to have significant impacts on codon-specific translation^18,43^. Given the tRNA specific rewiring of T-loop modifications in TRMT2A KO cells, particularly the loss of m^5^U54 in some tRNAs and the replacement of m^5^U54 with Ψ54 in others, we hypothesized that specific proteins might be differentially translated dependent on their codon content. To test this, we performed proteomics on TRMT2A-depleted cells and found significant changes in protein abundances (Figure 6C). We then performed codon enrichment analysis of differentially expressed proteins^18^. Strikingly, downregulated proteins were enriched for codons decoded by tRNAs with only m^5^U54 (e.g. Ile-UAU), and these codons were depleted from upregulated proteins. Conversely, proteins enriched for codons decoded by tRNAs with m^5^U54-to-Ψ54 switching (e.g. Arg-CCG) were not enriched among downregulated proteins rather, they were slightly enriched among upregulated proteins (Figure 6D). Importantly, applying the same codon enrichment analysis to RNA-seq from these cells did not reveal the same enrichment, indicating that the codon bias is driven by protein abundance rather than differences in mRNA abundance (Supplemental Figure 6D–F).

To more directly measure the impact of m^5^U54 and Ψ54 on mRNA translation, we developed dual-fluorescent reporter assays containing tandem codon repeats between mCherry and NeonGreen coding sequences flanked by F2A sequences^18,44^. The ratio of NeonGreen to mCherry fluorescence provides a quantitative readout of translational output through specific codon repeats. We designed reporters containing six repeats of: (1) codons decoded by tRNAs that only carry m^5^U54 (e.g., Ile-AUA decoded by Ile-UAU), (2) codons decoded by tRNAs that gain Ψ54 upon m^5^U54 loss (e.g., Arg-CGG decoded by Arg-CCG), (3) codons decoded by a tRNA that lacks U54 (e.g. Ile-AUC decoded by Ile-GAU), and (4) a control reporter with a scrambled sequence between the coding sequences (Figure 6E). We reasoned that if Ψ54 were redundant with m^5^U54, TRMT2A-depleted cells would show reduced translation of codons decoded by tRNAs bearing only m^5^U54, but rescued translation of codons decoded by tRNAs in which m^5^U54 is substituted by Ψ54.

Translational output of the scramble control was unchanged across WT, TRMT2A KO, and PUS10 KD cells (Figure 6E). In the TRMT2A KO/PUS10 KD cells, however, we observed a translation defect even for the scramble control and across all reporters, suggesting a global rather than codon-specific defect in cells lacking both U54-modifying enzymes (Supplemental Figure 6G). As predicted, reporters for codons decoded by tRNAs with large reductions in m^5^U54 and no replacement with Ψ54 (e.g. Ile-UAU) showed a pronounced drop in translational output in TRMT2A KO cells (Figure 6E, Supplemental Figure 6G). However, we also observed reproducible decreases in translation for codons decoded by tRNAs in which m^5^U54 was replaced by Ψ54 (e.g. Arg-CCG and Arg-CCU) in TRMT2A KO cells (Figure 6E, Supplemental Figure 6G), indicating that Ψ54 does not equally substitute for m^5^U54’s translation-enhancing effects. This was true even for Arg-CCG, in which loss of m^5^U54 leads to 100% substitution with Ψ54 (Figure 2A).

TRMT2A depletion has been identified as a suppressor of polyglutamine toxicity^45^ through an unknown mechanism. Because tRNAs Gln-CUG and Gln-UUG are among the tRNAs in which m^5^U54 is replaced with Ψ54 upon TRMT2A loss (Figure 2A, Supplemental Table S3A), we generated reporters containing six CAG or CAA repeats. We find that TRMT2A KO reduces translation of both reporters (Figure 6E), suggesting that impaired translation of CAG- and CAA-rich repeats due to replacement of m^5^U54 with Ψ54 in tRNA Gln-CUG and Gln-UUG could contribute to suppression of polyglutamine toxicity when TRMT2A is depleted.

In all cases, PUS10 depletion had more modest effects on translation (Figure 6E, Supplemental Figure 6G) . PUS10 KD does lead to a decrease in Ψ54 and Ψ55 along with a resulting increase in m^1^A58 across many tRNAs, so the observed translation difference in PUS10 KD cells could result from the cumulative impact of perturbation of T-loop modification circuits. Importantly, TRMT2A KO leads to minimal changes in other tRNA modifications (Figure 4), tRNA abundances (Figure 6A), and aminoacylation (Figure 6B), thus allowing attribution of codon-specific effects on translation to U54. Together, these results suggest a hierarchy of translation output based on modification at position 54: m^5^U > Ψ.

Collectively, we discovered competition between m^5^U54 deposited by TRMT2A and Ψ54 deposited by PUS10, which tunes codon-specific translation (Figure 7C).

**Figure 7.**
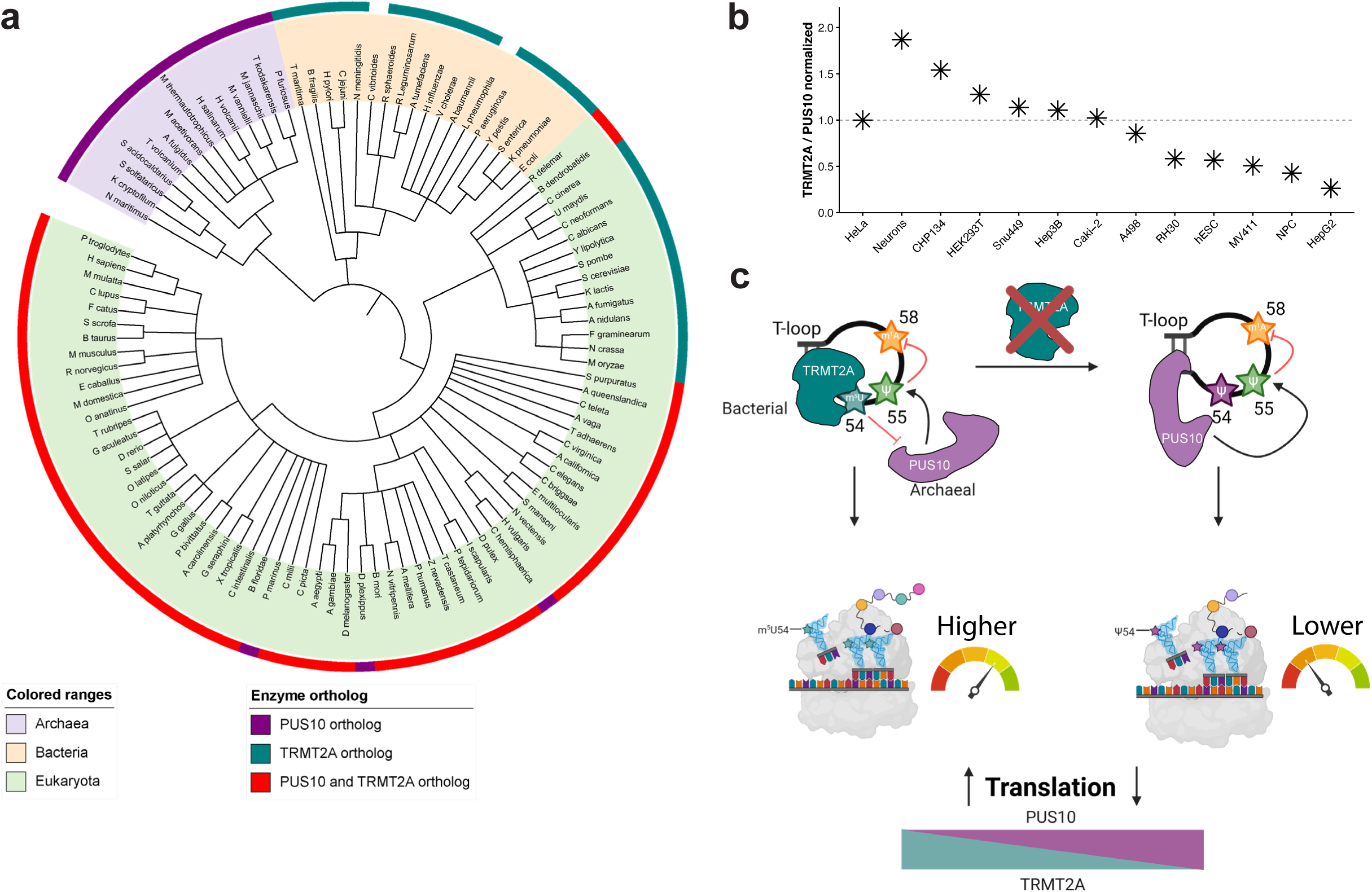
Competition between m⁵U54 and Ψ54 deposition shapes tRNA position 54 identity across evolution. (A) Phylogenetic tree of TRMT2A and PUS10 comparing evolutionary divergence across a random selection of archaea, eukaryotes, and gram-negative bacteria. Species were probed in the following order for presence of TRMT2A and PUS10: (1) OrthoDB presence of orthologs relating to TRMT2A/TrmA and PUS10, (2) Uniprot presence of homologs relating to TRMT2A/TrmA and PUS10, and (3) BacDive genome search for trmA gene. (B) Ratios of TRMT2A:PUS10 across a panel of cell lines as determined by western blot (Supplemental Figure 7) normalized to HeLa . (C) Schematic model representing the impacts of competition at position 54. TRMT2A (teal) and PUS10 (purple) compete for the same uridine substrate to deposit m⁵U54 or Ψ54 impacting modification chemistry across the T-loop in Ψ55 and m^1^A58. Changes in modification identity leads to translational output differences in a codon specific manner indicating a modification hierarchy for translational output with m^5^U54 > Ψ54.

## Discussion

### Competition as an outcome of dual enzyme inheritance

We uncovered an unexpected competition between TRMT2A and PUS10 for modifying the ancient T-loop region of tRNAs. While position 54 is modified in almost every tRNA, the identity of the modification diverges across tRNAs and domains of life. Further, some tRNAs have only pseudouridine, only m^5^U, or a mix of substoichiometric m^5^U and pseudouridine at this position, overturning the dogma that this position is ubiquitously modified.

This divergence has an evolutionary origin. Because Eukarya has chimeric origins in Bacteria and Archaea, eukaryotes inherited two distinct enzymatic activities, one from each lineage^14,15^. Throughout the course of eukaryotic diversification, however, eukaryotes such as *S. cerevisiae* may have lost PUS10 and retained only the bacterial methyltransferase Trm2, while others such as human and plants kept both TRMT2A and PUS10^14,46–48^ (Figure 7A).This retention leads to the competition that we identified in humans but is absent in yeast. The molecular determinants of which tRNAs are in competition versus which are exclusive targets of one enzyme remains to be addressed. Opposing nucleotide preference at –7, +5 and +6 suggest that local sequence context contributes to each enzyme’s preference for a given U54 in tRNA, and distinguishes sites of competition, though the basis of this substrate-selectivity awaits further study.

### Competition between chemically distinct RNA modifications

RNA-modifying enzymes of distinct evolutionary origins have been shown to converge on identical modification chemistries; for example, bacterial TrmD and archaeal/eukaryotic Trm5 represent two distinct enzymatic solutions for methylation of m^1^G37 in tRNAs^49^. Similarly, two gut bacterial metabolites in the same pathway (queuine and its precursor preQ1) have been shown to compete for a single enzyme, the queuine transferase QTRT1-QTRT2 heterodimer that modifies human tRNAs^50^. PUS10 and TRUB1 are an example of redundant enzymes carrying out the modification of Ψ55^2,42^ through the same mechanism. In contrast to these precedents, here we show an example of competition between two distinct RNA-modifying enzymes with mutually exclusive chemistries that modify the same position: methylation versus pseudouridylation. Together, these findings with two enzymes arising from distinct ancestral lineages suggest that a tunable mode of regulation emerged through the chimeric evolutionary origin of eukaryotes.

### A rewired RNA modification circuit

Consistent with observations in yeast, we saw only modest impacts of m^5^U54 loss on Ψ55 and m^1^A58: TRMT2A KO leads to a decrease in Ψ55 in only specific isodecoders of tRNA Arg-CCG and tRNA Arg-CCU as in *S. cerevisiae*^27^ (Figure 4D). Additionally, TRMT2A KO in human cells leads to modest tRNA-specific increases and decreases in m^1^A58 in a handful of other tRNA isoacceptors, suggesting tRNA-context-dependent effects (Figure 4C). Surprisingly, we also discovered impacts between neighboring modifications in the opposite direction: PUS10-dependent Ψ55 loss, but not Ψ54 loss, leads to a gain in m^1^A58 across most tRNAs (Figure 5). This suggests that Ψ55 or PUS10 binding antagonizes m^1^A58 installation in humans, in an inversion of the reported stimulatory relationship between Ψ55 and m^1^A58 in a subset of yeast tRNAs^26,27,51^. Therefore, an RNA modification circuit built from conserved ancient modifications can result in opposite outcomes in two eukaryotes, likely reflecting the greater density and complexity of RNA modifications in human tRNAs^2,9^ that gives rise to rewiring of RNA modification circuits. We identify rewiring of modification circuits across domains of life as a new paradigm in the epitranscriptome (Figure 5D).

### RNA modification identity tunes codon-specific translation

Our work establishes that m^5^U54 alters codon-specific translation across the proteome particularly for Ile-UAU-decoded codons, the tRNA that loses the most m^5^U in TRMT2A KO cells based on Nanopore direct RNA detection. We found that m^5^U and pseudouridine at position 54 are not interchangeable in their impacts on translation, but rather that the enhanced codon-specific translational output by m^5^U54 is stronger than that of Ψ54. Even when m^5^U54 is replaced with 100% pseudouridine, this is insufficient to rescue the translation-enhancing effect of m^5^U54 (Figure 6E). Previous work on an *E. coli* tRNA suggests that m^5^U54 increases the thermal stability of tRNAs providing a 6°C increase in the melting temperature of fMet-tRNA compared to unmodified uridine^52^. Pseudouridine could be inferior to m^5^U54 at supporting the reverse Hoogsteen interaction between U54 and m^1^A58 and at stabilizing the tRNA elbow interactions. Future work is needed to test this hypothesis. Our work is also consistent with the possibility that codon-specific differences in translation result from m^5^U’s known impacts on translocation. Upon TRMT2A loss, we see a decrease in cell viability (Supplemental Figure 1B) consistent with a fitness cost of the altered translation program in human cells. In *E. coli*, loss of m^5^U54 alone leads to a decrease in codon-specific translation,but does not result in a fitness cost under normal growth conditions^18^. The increased sensitivity of human cells to the single-enzyme loss may reflect the distinct and highly coordinated T-loop modification landscape in human tRNAs compared to bacterial tRNAs. In humans, TRMT2A depletion leads to loss of m^5^U54, gain of Ψ54 and remodels other T-loop modifications (Ψ55 and m^1^A58) in a context-specific manner.

### Tunable competition as an epitranscriptomic regulatory mechanism

Since TRMT2A and PUS10 act on pre-tRNA are both predominantly nuclear (Figure 3E,F), the competition occurs in a shared compartment during tRNA maturation, so the balance between the two enzymes, rather than their localization or order of access, likely determines which modification is installed. This raises the possibility that their relative levels may tune the modification outcome. We find that m^5^U54 and Ψ54 are not interchangeable, with m^5^U54 enhancing translation more than Ψ54. This result suggests that this competition may provide tunable regulation of translation in response to changing cellular conditions, an area of investigation that our work opens. Our Nanopore direct RNA data from HeLa cells with varying TRMT2A expression show dose-dependent changes in the position 54 mismatch signal consistent with a gain of Ψ54 in certain tRNAs (e.g., Arg-CCG; Supplemental Figure 1D), indicating that the m^5^U54/Ψ54 balance is set by the relative levels of TRMT2A and PUS10. Of note, TRMT2A and PUS10 protein levels decrease in neurons compared to stem cells and neural progenitor cells and the ratio of the two enzymes shifts to favor TRMT2A (Figure 7B, Supplemental Figure 7A). This may have important implications for neurodegenerative disease given that TRMT2A depletion has been identified as a suppressor of PolyQ toxicity^24^. We find that translation of tRNA Gln-CUG is impaired in TRMT2A KO (Figure 6E), providing a possible mechanistic explanation for why TRMT2A loss may suppress polyQ toxicity by potentially reducing translation of polyQ expansions.

### Complementary advances in uridine modification detection by sequencing

The lack of technologies for site-specific interrogation of m^5^U across tRNAs has limited the study of its regulation and function. Using synthetic standards and genetic depletion of position 54 modified enzymes, we benchmarked and demonstrated that m^5^U54 can be detected in a tRNA-specific manner. We also combined chemical labeling (BAC)^40^ of pseudouridines with isodecoder-resolved tRNA-specific cDNA sequencing (mim-tRNA-seq), calibrated against synthetic standards in each T-loop context, to quantify pseudouridine stoichiometry across tRNAs. Our discovery of modification-switching at position U54 was uniquely enabled by combining Nanopore direct tRNA sequencing, which can detect multiple kinds of modification simultaneously with cDNA-based tRNA sequencing following chemical labeling for validation. Both TRMT2A and PUS10 have been reported to modify mRNA, but whether the competition extends beyond tRNA is unknown^25,53^. Our work and approach realize a central promise of direct RNA sequencing and should prompt investigation into whether other RNA positions harbor similarly competitive modification landscapes that single, modification-specific methods have been unable to detect.

## Acknowledgements

We thank Dr. Chaitan Khosla for gifting the stock of HeLa cell line. We thank Alan Tung for help in designing bulk nucleoside digest LC/MS experiments. We thank the Nucleus CORE (Mengying Fu) and FACS Core (Quynh-Ann T. Lu) at Stanford. We thank Dr. Xiaojing Gao for gifting the plasmid construct used for the dual reporter designs^44^ . We thank Martinez lab members for feedback during manuscript preparation.

N.M.M. is a Biohub, San Francisco, Investigator. Funding was provided by a Rita Allen Foundation Award and a Packard Fellowship for Science and Engineering from the David and Lucile Packard Foundation to N.M.M; by T32GM136631 from the National Institutes of Health to N.R. Research reported in this publication was supported by the National Institute of General Medical Sciences of the National Institutes of Health. The content is solely the responsibility of the authors and does not necessarily represent the official views of the National Institutes of Health.

## Author Contributions

N.R. and N.M.M. wrote the manuscript. N.R. And N.M.M. conceived and designed experiments. N.R. performed experiments, data analysis and made figures. M.M. performed cell growth assays. S.J. and U.C. analyzed raw Nanopore direct tRNA sequencing signal data and edited the manuscript. N.M.M. conceived and supervised the study.

## Data and code availability

All custom code is available on github (https://github.com/martinezlab/ competition_t_loop). The majority of code was developed with the assistance of various AI agents, primarily Anthropic claude-opus-4.8. All AI-assisted code was reviewed for accuracy and edited by the authors before being used in analysis. Original data for raw images in the paper are available at Mendeley Data: DOI: 10.17632/83pw6hy2fm.1. Sequencing data generated for this paper are available on GEO or SDR: Direct RNA pod5 and fast5 files (SDR: https://doi.org/10.25740/sr012yz3048, https://doi.org/10.25740/fp447hm6284, https://doi.org/10.25740/bz324ww8171, https://doi.org/10.25740/kn411zp2461); Direct RNA fastq files and BAC-treated mim-tRNA-seq fastq files (GEO: GSE358401).

**Supplemental Figure 1. Characterization of TRMT2A depletion and Nanopore direct RNA detection of m⁵U at U54.**

(A) Basecall frequency of Nanopore Direct RNA reads of the synthetic m^5^U T-loop motif in representative contexts.

(B) CellTiter-Glo assays assessing cell proliferation upon loss of TRMT2A (n = 3 biological replicates). P-values were derived from an ordinary two-way ANOVA test.

(C) Pairwise comparisons of mismatch percentage at U54 across different conditions.

(D) Nanopore Direct RNA mismatch percentage at U54 across tRNAs in HeLa WT, TRMT2A KO and TRMT2A KD cells (n ≥ 2 biological replicates). Mismatch % = ((A + G + C reads) / (A + G + C + U reads)) × 100.

(E) Global mismatch percentage at U54 by sequence motif from Nanopore direct RNA sequencing across tRNAs in HeLa WT, TRMT2A KD and TRMT2A KO cells. Each point represents the average mismatch percentage of an individual tRNA isoacceptor (n ≥ 2 biological replicates).

**Supplemental Figure 2. Quantification of Ψ54 and competition between TRMT2A and PUS10.**

(A) Ψ54 titration curve using synthetic oligonucleotide standards to estimate pseudouridine in BAC-treated mim-tRNA-seq libraries, based on U-to-C mismatch rate ((C reads / (U + C reads)) × 100) in representative U54 motifs.

(B) Nanopore Direct RNA mismatch percentage (n = 2 biological replicates) versus pseudouridine stoichiometry (n = 3 biological replicates) at U54 in HeLa WT tRNA isoacceptors.

(C) Heatmap of BAC-mim-tRNA-seq U-to-C mismatch percentage across reported pseudouridine positions in tRNAs in HeLa WT (n = 3 biological replicates). U-to-C mismatch % = (C reads / (U + C reads)) × 100.

(D) Differential sequence logo between various tRNA groupings related to Ψ54 in HeLa WT tRNAs

**Supplemental Fig. 3 Nanopore Direct RNA mismatch changes at U54 across conditions.**

(A) Western blot of HeLa PUS10 knockdown (KD) cell line probed with antibodies against PUS10 and Vinculin as a loading control(left). Graphical quantification of PUS10 expression levels (right).

(B) Change in Nanopore direct RNA mismatch percentage at U54 across tRNAs in multiple conditions (n = 2 biological replicates).

(C) Basecall frequency of Nanopore Direct RNA reads of T-loop modification sites in pre-tRNAs vs. mature tRNAs by direct RNA nanopore sequencing. Per-position mismatch percentage at m⁵U54, Ψ55, and m^1^A58 for five intron-containing tRNA isoacceptors (Arg-UCU, Ile-UAU, Leu-CAA, Tyr-AUA, Tyr-GUA) in HeLa WT cells. For each isoacceptor, mismatch frequency is compared between the intron-retaining pre-tRNA (bottom) and the spliced, mature tRNA (top) (n = 2 biological replicates).

(D) Representative images of immunofluorescence (IF) staining with antibodies against TRMT2A and PUS10 and DAPI staining of nuclei determining localization of TRMT2A and PUS10.

**Supplemental Figure 4. T-loop modification network analysis across tRNAs.**

(A) Alignment of tRNAs to match canonical positions using Stockholm format.

(B) Change in Nanopore direct RNA mismatch percentage across tRNAs, including the variable loop, in HeLa WT compared to HeLa TRMT2A KO (n = 2 biological replicates). Mismatch % = (non-canonical reads / (A + G + C + U reads)) × 100.

(C) Input U-to-C mismatch percentage in non-BAC-treated samples, used for correction at U54 and U55.

(D) Heatmap of Nanopore direct RNA delta U-to-C mismatch percentage at known pseudouridine positions across tRNAs in HeLa WT and TRMT2A KO (n = 2 biological replicates) (U-to-C mismatch % = (C reads / (U + C reads)) × 100).

(E) Heatmap of BAC-mim-tRNA-seq U-to-C Mismatch % at known pseudouridine positions across tRNAs in HeLa WT and TRMT2A KO (n=3 biological replicates) (U-to-C mismatch % = (C reads / (U + C reads)) × 100).

**Supplemental Figure 5. PUS10-dependent effects on m¹A58.**

(A) Relative m¹A58 levels in HeLa TRMT2A KO versus TRMT2A KO/PUS10 KD, measured using mim-tRNA-seq mismatch rates at the A58 position (n = 3 biological replicates). Top: statistically significant tRNAs are colored. Bottom: paired representation of statistically significant changes in m¹A58 abundance in specific tRNAs; only the top 20 largest changes in isodecoders are displayed for clarity. Data are presented as mean ± s.e.m.

(B) Correlation between the change in signal for Ψ55 and m¹A58 across tRNA isodecoders in TRMT2A KO versus TRMT2A KO/PUS10 KD.

(C) Correlation between the change in signal for Ψ54 and m¹A58 across tRNA isodecoders in TRMT2A KO versus TRMT2A KO/PUS10 KD.

**Supplemental Figure 6. Transcriptomic analysis and codon usage in TRMT2A KO cells.**

(A) Log₂ fold change in tRNA levels between HeLa WT and TRMT2A KO cells (n = 2 biological replicates), measured by Nanopore direct RNA sequencing at the isoacceptor level. Differential abundance was determined using DESeq2 on read counts.

(B) Log₂ fold change in tRNA levels between HeLa WT and TRMT2A KO cells (n = 3 biological replicates), measured by mim-tRNA-seq at the isodecoder level. Differential abundance was determined using DESeq2 on read counts.

(B) Global tRNA charging % measured by mim-tRNA-seq across tRNA isodecoder in HeLa WT and TRMT2A KO cells. Each point represents the average charging percentage of an individual tRNA isodecoder (n = 3 biological replicates).

(A) Log₂ fold change in mRNA levels between HeLa WT and TRMT2A KO cells (n = 2 biological replicates), measured by RNA-seq. Differential abundance was determined using DESeq2 on read counts.

(E) Relative codon usage difference in RNA-seq data ((log₂ fold change of a codon in upregulated RNA / background) − (log₂ fold change of a codon in downregulated RNA / background)) in HeLa WT versus TRMT2A KO (n = 3 biological replicates) plotted against the change in Nanopore direct RNA mismatch percentage at U54 across tRNAs in HeLa WT versus TRMT2A KO (n = 2 biological replicates).

(F) Comparison of relative codon usage difference in RNA-seq data versus proteomics data.

(G) Dual-reporter assay with 6-repeat codons to assess codon-specific translation effects (n = 3 biological replicates) in HeLa WT, TRMT2A KO, PUS10 KD and TRMT2A KO/PUS10 KD cells.

**Supplemental Figure 7. Cell Panel of TRMT2A/PUS10 Ratio**

(A) WESTERN blots of TRMT2A, PUS10, and GAPDH across various cell types.

**Supplemental Table 1. Direct tRNA Nanopore Mismatch Data for TRMT2A depletion cell lines**

(A) Mismatch percentage at U54 across tRNAs in WT, TRMT2A KD, and TRMT2A KO reads

(B) Read information at every position across tRNAs in HeLa WT and TRMT2A KO reads

**Supplemental Table 2. BAC-mim-tRNA-seq calibration curve determination**

(A) Read information at every pseudouridine position in synthetic oligos used for calibration curve determination

**Supplemental Table 3. Pseudouridine occupancy at position 54 by BAC-mim-tRNA-seq for HeLa WT, TRMT2A KO, PUS10 KD, and TRMT2A KO/PUS10 KD cell lines.**

(A) Pseudouridine occupancy at position 54 across tRNA isoacceptors.

(B) Pseudouridine occupancy at position 54 across tRNA isodecoders.

**Supplemental Table 4. Direct tRNA Nanopore Mismatch Data for HeLa WT, TRMT2A KO, PUS10 KD, and TRMT2A KO/PUS10 KD cell lines.**

(A) Mismatch percentage at U54 across tRNAs in WT, TRMT2A KO, PUS10 KD, and TRMT2A KO/PUS10 KD reads.

**Supplemental Table 5. Ψ54, Ψ55, and m1A58 mismatch data from BAC-mim-tRNA-seq in HeLa WT, TRMT2A KO, PUS10 KD, and TRMT2A KO/PUS10 KD cell lines**

(A) U-to-C Mismatch data from BAC-mim-tRNA-seq at Ψ54 and Ψ55 and mismatch data at m1A58 across tRNA isoacceptors.

(B) U-to-C Mismatch data from BAC-mim-tRNA-seq at Ψ54 and Ψ55 and mismatch data at m1A58 across tRNA isodecoders.

**Supplemental Table 6. tRNA abundance counts in HeLa WT and TRMT2A KO cell lines**

(A) tRNA abundances derived from mim-tRNA-seq for tRNA isoacceptors.

(B) tRNA abundances derived from mim-tRNA-seq for tRNA isodecoders.

**Supplemental Table 7. tRNA charging counts in HeLa WT and TRMT2A KO cell lines**

(A) tRNA charging percentages derived from mim-tRNA-seq for tRNA isoacceptors.

(B) tRNA charging percentages derived from mim-tRNA-seq for tRNA isodecoders.

**Supplemental Table 8. Proteomic spectra counts in HeLa WT and TRMT2A KO cell lines**

(A) Normalized spectra counts from mass spectrometry proteomics in HeLa WT and TRMT2A KO cell lines.

## Methods

### Cell Culture Standards

Human cervical cancer cells HeLa were grown in high glucose DMEM (ThermoFisher #11965118) supplemented with 10% fetal bovine serum (FBS HyClone SH30071.03), 1% Penicillin-Streptomycin (ThermoFisher #15140163), and 1% L-Glutamine (ThermoFisher #25030081). Cells were grown at 37°C with 5% CO_2_ and maintained at sub-confluency.

### Cell Line Generation

#### TRMT2A dox-inducible knockdown

HeLa cells with a doxycycline-inducible TRMT2A knockdown were generated using a lentiviral approach. Lentivirus was produced with Lipofectamine 3000 (ThermoFisher #L3000008). 2 µg of the desired vector was combined with 1.8 µg psPAX2, 0.2 µg pCMV-VSV-G, 10 µL Lipofectamine 3000, and 100 µL Opti-MEM according to the manufacturer’s instructions. The mixture was incubated for 15 min and added dropwise to adherent HEK293T cells in a P6 dish at 80% confluency. 24 h later, the medium was passed through a 0.45 µm cellulose acetate filter to collect viral particles. HeLa cells had been seeded in a 6 cm plate at 600,000 cells the day prior. Medium was removed from these cells and replaced with 3 mL fresh medium, 3 mL virus-containing medium, and 6 µL of 10 mg/mL polybrene. The medium was changed 24 h later, and cells were placed under 2 µg/mL puromycin selection for 48 h, until an uninfected control had perished. Cells were allowed to recover for 5 days before collection.

#### TRMT2A knockout

HeLa cells with a TRMT2A knockout were generated using a dual-guide CRISPR-Cas9 approach. Guide RNAs were designed with the CRISPR Guide Design Tool on Benchling and cloned into the pSpCas9(BB)-2A-GFP (PX458) backbone. pSpCas9(BB)-2A-GFP (PX458) was a gift from Feng Zhang (Addgene plasmid #48138; http://n2t.net/addgene:48138; RRID:Addgene_48138)^54^. Guide RNAs were ordered as forward and reverse oligonucleotides and annealed (Oligo 1 forward: CACCCTCCAGTTTAAAGATCTCAG; Oligo 1 reverse: AAACCTGAGATCTTTAAACTGGAG; Oligo 2 forward: CACCGCAAGACACCCACGTCACAG; Oligo 2 reverse: AAACCTGTGACGTGGGTGTCTTGC). Oligos were annealed by mixing each oligo (100 µM) in equal ratio with 2× volume of 1× annealing buffer (10 mM Tris-HCl pH 7.5–8.0, 50 mM NaCl, 1 mM EDTA). The solution was incubated at 95 °C in a thermocycler for 5 min and ramped to 22 °C at 5 °C/min. Oligos were then phosphorylated with T4 PNK (NEB #M0201L). 1 µg of pSpCas9(BB)-2A-GFP (PX458) was digested with BbsI, and the annealed guide RNAs were ligated into the vector with T4 DNA Ligase (NEB #M0202S). Plasmids were transformed into One Shot Stbl3 Chemically Competent *E. coli* (ThermoFisher #C737303) and verified by Plasmidsaurus sequencing. 5 µg of each guide plasmid was separately combined with 30 µL X-tremeGENE 9 DNA Transfection Reagent (Sigma-Aldrich #6365779001) and 250 µL Opti-MEM according to the manufacturer’s instructions. Each mixture was incubated for 15 min and added dropwise to adherent HeLa cells in a 6-well plate at 80% confluency. Cells were FACS-sorted for GFP positivity on a BD FACSAria II. Sorted cells were seeded as single cells in 96-well plates and grown to confluency. Colonies were harvested and screened for TRMT2A expression.

#### PUS10 knockdown

HeLa cells with PUS10 knockdown were generated following previous literature^55^.

#### Doxycycline-inducible TRMT2A shRNA knockdown

HeLa dox-inducible cells were plated at subconfluency in medium containing 500 ng/mL doxycycline (Sigma-Aldrich #D5207-10G). 72 h later, cells were collected for protein and RNA extraction.

### RNA Extraction

RNA was extracted following the manufacturer’s instructions for TRIzol (ThermoFisher #15596018). Briefly, chloroform was added to the homogenized cell–TRIzol mixture, mixed thoroughly, and incubated at room temperature for 3 min. Samples were centrifuged at 12,000 ×g for 15 min at 4 °C. The upper aqueous phase was transferred to a new tube for RNA extraction, and the lower organic phase was retained for protein extraction. An equal volume of isopropanol was added to the aqueous phase, and samples were incubated at −20 °C for 30 min. Samples were centrifuged at 12,000 ×g for 10 min at 4 °C and the supernatant discarded. The RNA pellet was washed once with 75% ethanol and centrifuged at 7,500 ×g for 5 min at 4 °C, and the supernatant discarded. The pellet was air-dried and resuspended in RNase-free water. Concentration was quantified using the Qubit RNA Broad Range Assay (ThermoFisher #Q10211).

tRNA-enriched libraries were prepared using RNA Clean & Concentrator-25 (Zymo #R1017) columns following the instructions for retaining RNAs 17–200 nt in length.

### Protein Extraction

From the TRIzol extraction, 150 µL of the lower organic phase was combined with 1,350 µL of ice-cold methanol and vortexed to mix. Samples were centrifuged at 14,000 ×g for 10 min at 4 °C and the supernatant discarded. The pellet was washed with 1 mL ice-cold methanol, centrifuged at 14,000 ×g for 10 min at 4 °C, and the supernatant discarded. The pellet was then washed with 80% ethanol, centrifuged at 14,000 ×g for 10 min at 4 °C, and the supernatant discarded. The protein pellet was air-dried at room temperature and resuspended in freshly prepared 1% SDS, 100 mM TEAB. Samples were incubated at room temperature overnight for full resuspension and quantified by BCA assay (ThermoFisher #23227). Samples were stored at −80 °C until needed.

### In vitro transcription

In vitro transcription was performed using the MEGAshortscript Kit (ThermoFisher #AM1354). Briefly, the 10× T7 reaction buffer and the four nucleotide triphosphate solutions (75 mM each) were thawed at room temperature, briefly vortexed, and spun down. Each reaction contained 2 µL of 10× T7 reaction buffer, 2 µL of each NTP solution, 8 µL of template DNA (2 pmol), and 2 µL of T7 enzyme mix. Reactions were incubated at 37 °C for 4 h, followed by the addition of 2 U of TURBO DNase. An equal volume of gel loading buffer (95% formamide, 18 mM EDTA, 0.025% xylene cyanol, and 0.025% bromophenol blue) was added, and full-length RNA molecules were resolved on 8% polyacrylamide, 7 M urea gels and visualized under blue light after 3 min of staining with SYBR Gold. RNA was excised and eluted with 1 mL of 300 mM NaOAc, 1 mM EDTA supplemented with RNase inhibitor overnight at 4 °C. Eluates were passed through a Corning Spin-X column at 10,000 ×g for 5 min, followed by the addition of an equal volume of isopropanol and 1.5 µL of 20 mg/mL glycogen. Precipitation reactions were incubated at −20 °C overnight and centrifuged at 21,300 ×g for 20 min at 4 °C. RNA pellets were washed twice with 70% ethanol and resuspended in 100 µL nuclease-free H₂O per pellet. RNA was quantified using the Qubit RNA BR Assay Kit.

### Western Blots

Protein lysates were quantified by BCA assay (ThermoFisher #23225), diluted with 5× Laemmli buffer, boiled at 95 °C for 5 min, and loaded onto precast Mini-PROTEAN TGX gels (Bio-Rad #4561096). Gels were run at 80 V for 30 min followed by 120 V for 60 min. Proteins were transferred to Immobilon-P PVDF membrane (Millipore) at 200 mA for 2 h. Membranes were blocked for at least 20 min in 5% milk in TBST, then incubated overnight in primary antibody diluted in Intercept (TBS) Blocking Buffer and Diluent Kit (LI-COR Biosciences #927-66003). Primary antibodies were anti-TRMT2A (Proteintech #16199-1-AP, 1:500), anti-PUS10 (Abcam #ab313622, 1:500), and anti-GAPDH (6C5) (ThermoFisher #AM4300, 1:7,000). Membranes were washed three times with TBST and incubated for 2 h in secondary antibody at 1:7,000 dilution: IRDye 800CW Donkey anti-Mouse IgG (LI-COR #926-32212) for GAPDH and IRDye 680RD Goat anti-Rabbit IgG (LI-COR #926-68071) for TRMT2A and PUS10. For some blots, both primary and secondary antibodies were diluted in Proteintech Blotting Accelerator Buffer (Proteintech #PR20039) in place of the Intercept diluent. Following three washes, membranes were imaged on a LI-COR Odyssey FC Imaging System. Results were quantified in ImageJ and normalized to the loading control.

### Bulk Nucleoside Digestion LC-MS/MS

tRNA-enriched fractions were prepared using the Zymo RNA Clean & Concentrator-5 (Zymo #R1016). Total RNA or tRNA-enriched fractions were digested and dephosphorylated with nuclease P1. 2.72 µg of total RNA or 1 µg of tRNA was digested in a 30 µL reaction containing 2 U of nuclease P1 (NEB #M0660S) in P1 buffer (7 mM sodium acetate pH 5.2, 0.4 mM ZnCl₂) at 37 °C for 2 h. Samples were then dephosphorylated by the addition of 1.5 µL Antarctic Phosphatase (NEB #M0289) and 3.5 µL of 10× Antarctic Phosphatase buffer and incubated at 37 °C for 2 h. Solutions were diluted to 100 µL with P1 buffer. 10 µL of each sample was injected onto a ZORBAX Eclipse Plus C18 RR column (2.1 × 100 mm, 3.5 µm) on an Agilent 6470 triple quadrupole (QQQ) LC-MS/MS system. Nucleoside standards were run separately with each trial. Modified nucleoside levels were quantified relative to the canonical nucleosides (A, U, G, and C).

### Cell Proliferation Growth Assays (CellTiter-Glo)

On day 0 (t0), WT or TRMT2A KO HeLa cells were seeded at 500 cells per well in triplicate into 96-well white plates, with a separate well set prepared for each timepoint. Immediately after seeding, 75 μL of CellTiter-Glo® 2.0 reagent (Promega, USA) was added to the t0 wells. Plates were covered with foil and incubated with gentle agitation at room temperature for 10 min, and luminescence was measured on a Tecan Spark plate reader with a 1000 ms integration time. The remaining plates were incubated at 37 °C and processed identically at t1 (24 h), t3 (72 h), and t5 (120 h). Raw luminescence values were background-subtracted using media-only control wells and normalized to the t0 signal. Normalized growth (fold change) was analyzed by ordinary two-way ANOVA with genotype (WT vs. TRMT2A KO) and time as factors, and statistical significance between WT and TRMT2A KO cells was assessed from the main effect of genotype.

### RNA-Seq

RNA-Seq was performed on three biological replicates each of WT and TRMT2A KO HeLa cells. Library preparation, sequencing, and primary read processing were performed by Plasmidsaurus. Briefly, FASTQ quality was assessed with FastQC v0.12.1, and reads were quality-filtered with fastp v0.24.0 using poly-X tail trimming, 3′ quality-based trimming, a minimum Phred quality score of 15, and a minimum length of 50 bp. Filtered reads were aligned to the human reference genome (**[GRCh38]**) with STAR v2.7.11 using non-canonical splice junction removal and output of unmapped reads, followed by coordinate sorting with samtools v1.22.1. PCR and optical duplicates were removed by UMI-based deduplication with UMIcollapse v1.1.0. Alignment quality, strand specificity, and read distribution across genomic features were assessed with RSeQC v5.0.4 and Qualimap v2.3 and aggregated with MultiQC v1.32. Gene-level counts were generated with featureCounts (Subread v2.1.1) using strand-specific counting, fractional assignment of multi-mapping reads, exon and 3′ UTR features, and grouping by gene_id, and were annotated with gene biotype and additional metadata from the reference GTF.

All downstream analyses, including differential expression and all reported figures, were performed in-house on the Plasmidsaurus-supplied count matrix. Differential expression analysis was performed in R v4.3.3 using DESeq2 v1.40.2. Counts were rounded to integers, genes with zero counts across all samples were removed, and genes were further filtered to require at least 10 total counts across all samples. Size factors were estimated by the median-of-ratios method, and differential expression between TRMT2A KO and WT was tested using the Wald test with WT as the reference level. Genes were considered significant at a Benjamini–Hochberg-adjusted *p*-value < 0.05 and |log₂ fold change| > 1. For visualization and sample-level quality control, counts were transformed using the variance-stabilizing transformation (VST); principal component analysis and sample-to-sample Euclidean distance heatmaps were generated from VST-transformed values. Gene Ontology over-representation analysis (Biological Process, Molecular Function, and Cellular Component) and gene set enrichment analysis (GSEA) were performed with clusterProfiler v4.8.2 and org.Hs.eg.db v3.17.0, with genes ranked by log₂ fold change for GSEA. Hallmark gene set enrichment was performed against the MSigDB Hallmark collection obtained via msigdbr v25.1.0. Enrichment significance thresholds were set at a Benjamini–Hochberg-adjusted *p* < 0.05 for GO analyses and *p* < 0.25 for Hallmark GSEA. Plots were generated using ggplot2 (tidyverse v2.0.0), enrichplot v1.20.0, pheatmap v1.0.13, ggrepel v0.9.5, and RColorBrewer v1.1.3.

### Nanopore Direct RNA tRNA Sequencing

Library preparation was adapted from the Nano-tRNA-seq protocol^32^ using RNA004 chemistry (Kit # SQK-RNA004). Briefly, bulk RNA was deacylated in 100 mM Tris-HCl (pH 9.0) at 37 °C for 30 min. Deacylated tRNAs were recovered using RNA Clean & Concentrator-25 (Zymo #R1017) columns following the instructions for retaining RNAs 17–200 nt in length. RNA was quantified using the Qubit RNA HS Assay Kit. A splint adapter was ligated at a 1.2:1 adapter:tRNA molar ratio. Ligated tRNA libraries were prepared following the Oxford Nanopore Direct RNA Sequencing protocol. Custom barcodes or the Oxford Nanopore Direct RNA Barcoding Kit (Kit # SQK-DRB004.24) were used for sample multiplexing. Libraries were sequenced on a MinION or PromethION flow cell.

### Nanopore Direct RNA Bioinformatics

Pooled samples were demultiplexed using Seqtagger^56^ or MinKNOW. POD5 files were basecalled with Dorado v1.0.0 using the rna004_130bps_hac@v3.0.1 model on GPU. All Us were converted to Ts before mapping. Reads longer than 1,000 nt were removed, and the remaining reads were aligned to a tRNA isoacceptor reference with BWA-MEM using parameters tuned for nanopore tRNA reads (-W13 -k6 -xont2d -T20). Alignments were converted to BAM, sorted, and indexed with samtools v1.22.1. Alignments were filtered to a minimum mapping quality of 1 (MAPQ ≥ 1). Positional mismatch information was extracted from the MAPQ ≥ 1 filtered BAM files using ModDetect^36^ . The mismatch percentage at each position was calculated as the proportion of reads deviating from the canonical base, i.e. [(A + G + C) / (A + G + C + U)] × 100 for a reference uridine position.

### Illumina tRNA Sequencing (BAC-mim-tRNA-seq)

Libraries were constructed using the mim-tRNA-seq library protocol^30^ , substituting Induro RT (NEB #M0681) for the reverse transcriptase owing to commercial availability. For BAC-treated libraries, an additional BAC treatment step was performed immediately prior to cDNA synthesis. 3′-ligated RNA was added to a 20 µL reaction containing 250 mM 2-bromoacrylamide (Ambeed #A473636) and 625 mM phosphate buffer (pH 8.5) and incubated at 85 °C for 30 min. The reaction was purified on a Micro Bio-Spin P-6 Tris column (Bio-Rad #7326221) followed by a Zymo-IC column with RNA Binding Buffer (# C1004). BAC-treated RNA was eluted in 10 µL water and carried directly into the RT step. Libraries were sequenced on a NextSeq 2000 (P1 or P2 flow cell).

Reads were processed with a modified version of mim-tRNA-seq (mimseq) v1.3.9, in which pseudouridine positions were added to the additionalMods.txt annotation file to enable their inclusion in misincorporation-based detection. mimseq was run with the following parameters: species Hsap, cluster identity 0.97, minimum coverage 0.0005, maximum mismatch tolerance 0.075, and WT as the control condition, using local Modomics annotations. tRNA modification levels were compared between conditions using custom scripts (available at https://github.com/martinezlab/competition_t_loop).

### Web Logo Analysis

To identify sequence features associated with pseudouridylation at position 54, per-replicate calibrated pseudouridine (Ψ) levels were derived from the BAC-mim-tRNA-seq mismatch data (coverage-weighted misincorporation, corrected for isodecoder-level input background and converted to Pseudouridine % using motif-specific calibration). tRNA isoacceptors were classified by replicate-level Welch’s *t*-tests with an effect-size floor (*p* < 0.05 and a mean change ≥ 5%) into PUS10-dependent sites, sites with increased Ψ in TRMT2A KO, and fully pseudouridylated sites in WT, with a random group of tRNAs included as a negative control. T-loop motif sequences spanning positions −7 to +7 relative to the position 54 uridine were extracted from the tRNA isoacceptor reference and deduplicated to one consensus sequence per isoacceptor with per-position letter heights scaled by the Jensen–Shannon divergence between each classified group and the complementary background. All analyses were performed in R. Full code is available at https://github.com/martinezlab/competition_t_loop/.

### Mass Spectrometry Proteomics

Portions of each cell lysate were digested using S-Trap mini plates, and peptides were cleaned up with C18 columns. 50 ng of each sample (whole proteome) was analyzed on a timsTOF Ultra 2 mass spectrometer coupled to a Vanquish Neo LC system, with approximately 1 h per run. Data were acquired in data-independent acquisition (DIA) mode. Spectra were searched with FragPipe/DIA-NN against the Swiss-Prot human protein database (canonical sequences, no isoforms).

### Proteomics Data Analysis

Differential abundance analysis was performed in R using limma on the DIA-NN protein group matrix. Protein intensities were filtered to require at least two valid values in at least one condition, log₂-transformed, and missing values were imputed per sample from a down-shifted distribution (sample minimum − 1.8). A linear model was fit with limma and empirical Bayes moderation. Significance was defined as a Benjamini–Hochberg-adjusted *p*-value < 0.05 and |log₂ fold change| > 1. Full analysis code is available at https://github.com/martinezlab/competition_t_loop/.

### Codon Bias Analysis

Relative codon usage analysis was adapted from previously described approaches^18^. Proteins were grouped by their TRMT2A KO vs. WT differential abundance (significantly upregulated or downregulated at adjusted *p* < 0.05 and |log₂ fold change| > 1), with the remaining quantified proteins used as the experimental background. For each group, codon frequencies were computed per 1,000 codons, and relative codon usage was calculated as the ratio of group frequency to the experimental background frequency. Differential codon usage was assessed using gene-level Wilcoxon rank-sum tests (comparing per-gene relative-usage distributions) and group-level χ² tests on pooled codon counts (Fisher’s exact test where expected counts were < 5), with Benjamini–Hochberg correction. Analyses were performed in R. Full code is available at https://github.com/martinezlab/competition_t_loop/.

### Dual-Fluorescence Reporter Assays

WT, TRMT2A KO, PUS10 KD, and TRMT2A KO PUS10 KD HeLa cells were seeded in 48-well plates at 30,000 cells per well. The following day, cells were transfected with dual-fluorescence reporter constructs encoding mCherry and mNeonGreen, in which a codon-repeat test sequence is inserted upstream of mNeonGreen with flanking F2A sequences in between the codon repeat and each reporter. Transfections were performed in triplicate with Lipofectamine 3000: per well, 0.25 µg DNA was combined with 0.5 µL P3000 reagent in 12.5 µL Opti-MEM and added to 0.375 µL Lipofectamine 3000 in 12.5 µL Opti-MEM, incubated 15 min at room temperature, and 25 µL added per well. After 24 h, cells were trypsinized and analyzed by flow cytometry on a NovoCyte Quanteon. Live cells were gated and mCherry-positive cells selected. The per-replicate mean mNeonGreen and mean mCherry fluorescence were recorded, and the mNeonGreen/mCherry ratio was used as the reporter readout.

Reporter ratios were analyzed in R. For each replicate, signal was background-corrected by subtracting the paired untreated control, and the mNeonGreen/mCherry ratio was computed and normalized within each codon reporter to the WT mean (WT = 1). Differences between each knockout/knockdown condition and WT were assessed per codon reporter using Dunnett’s test against WT. Error bars represent the standard error of the mean across replicates. Full code is available at https://github.com/martinezlab/competition_t_loop.

### Immunofluorescence

HeLa WT, TRMT2A KO, PUS10 KD, and TRMT2A KO/PUS10 KD cells were seeded in 24-well plates at 50,000 cells per well and allowed to adhere overnight. Cells were washed once with 1× PBS, fixed with 500 μL of 4% paraformaldehyde (diluted from 16% stock in PBS) per well for 10 min at room temperature with rocking, and washed twice with 1× PBS. Cells were permeabilized with 300 μL of 0.5% Triton X-100 in PBS for 10 min at room temperature with rotation and washed three times with 1× PBS. Samples were blocked with 120 μL of IF blocking buffer (5% FBS in PBS) in a humidity chamber at 37 °C for 1 h. Samples were then incubated with 120 μL of primary antibody (anti-TRMT2A or anti-PUS10, Abcam; each diluted 1:500 in IF blocking buffer) in a humidity chamber at 37 °C for 1 h, and washed once for 5 min each with 1× PBS at room temperature with rotation. Samples were incubated with 120 μL of secondary antibody (Alexa Fluor 488–conjugated anti-rabbit, 1:1000 in IF blocking buffer) for 30 min at room temperature, protected from light. Samples were washed once with 1× PBS, followed by a brief final wash, stained with DAPI, and stored in 1× PBS until imaging.

### Quantification of nuclear localization by immunofluorescence

Nuclear localization of TRMT2A and PUS10 was quantified from immunofluorescence images using R (v4.x) with the EBImage package. For each field of view, paired DAPI and FITC channels were acquired as raw 16-bit TIFF images and processed on linear (non-display-enhanced) intensities to preserve quantitative relationships. Nuclei were segmented from the DAPI channel: images were normalized to [0,1], smoothed with a Gaussian blur (σ = 2), and binarized by adaptive thresholding (window = 51 px, offset = 0.02). Binary masks were refined by hole filling and morphological opening (3-px disc), and touching nuclei were separated by a distance-transform watershed. Objects smaller than 150 px were discarded as debris, and the resulting nuclear masks were dilated with a disc-shaped structuring element (5 px for PUS10, 9 px for TRMT2A) to fully encompass each nucleus.

FITC signal was background-subtracted by estimating background as the 99th percentile of all extranuclear (non-mask) pixel intensities and subtracting this value from every pixel (negative values set to zero). For each image, the nuclear fraction was calculated as the total background-subtracted FITC intensity within nuclear masks divided by the total background-subtracted FITC intensity across the entire image. Three independent images (replicates) were analyzed per antibody.

To compare the nuclear fraction of TRMT2A and PUS10 in WT cells, group means were plotted as bar graphs with error bars representing the standard deviation (SD), and individual replicate values overlaid as points (n = 3 per antibody). Statistical significance was assessed using an unpaired, two-tailed Welch’s *t*-test (unequal variance). Segmentation accuracy and background subtraction were verified for every image by inspection of QC overlays. Full code is available at https://github.com/martinezlab/competition_t_loop.

