## Supplemental Figures for "Competition between two ancestral enzymes sets tRNA T-loop modification chemistry and tunes translation"

### Supplemental Figure 1

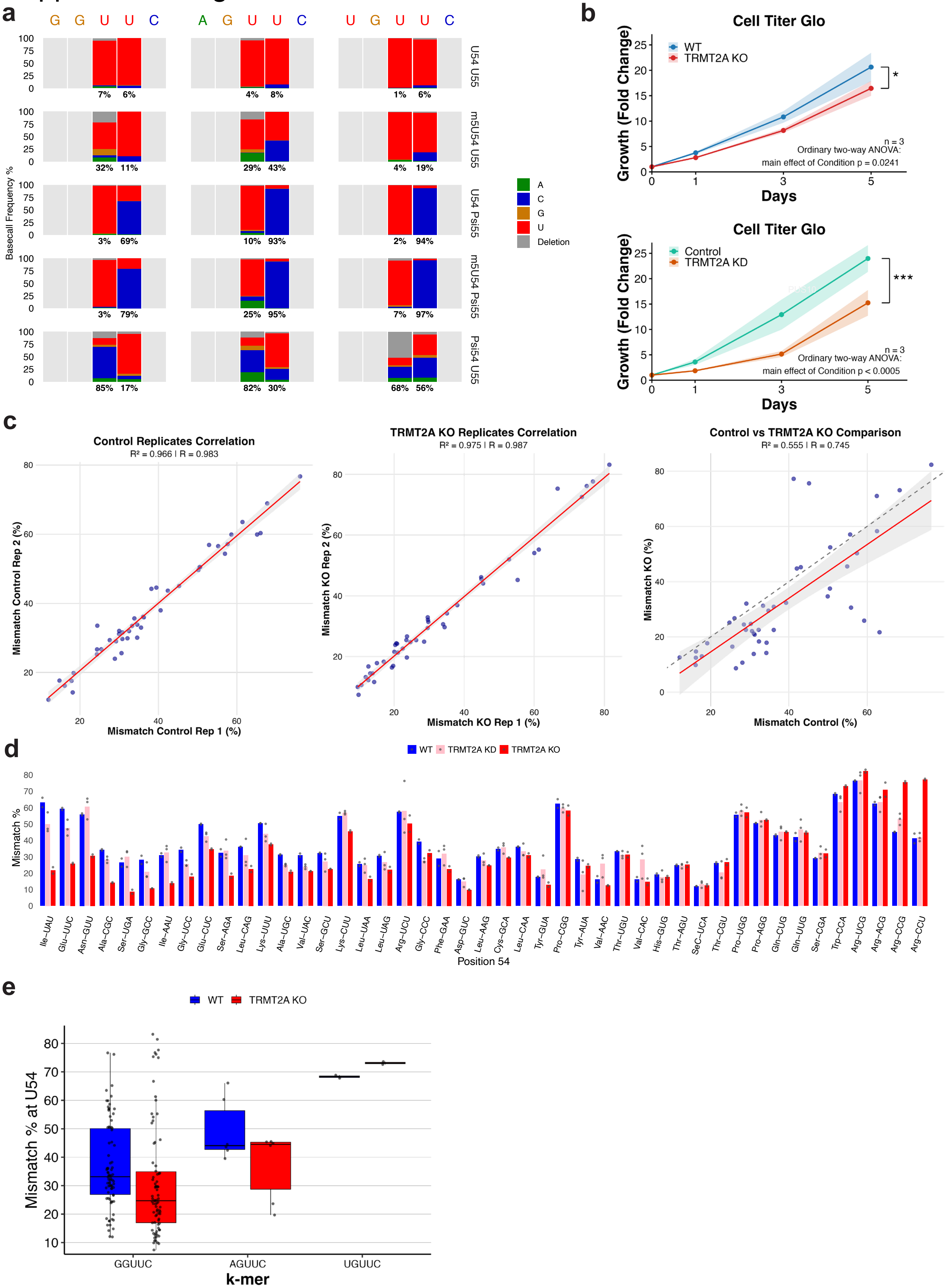

### Supplemental Figure 2

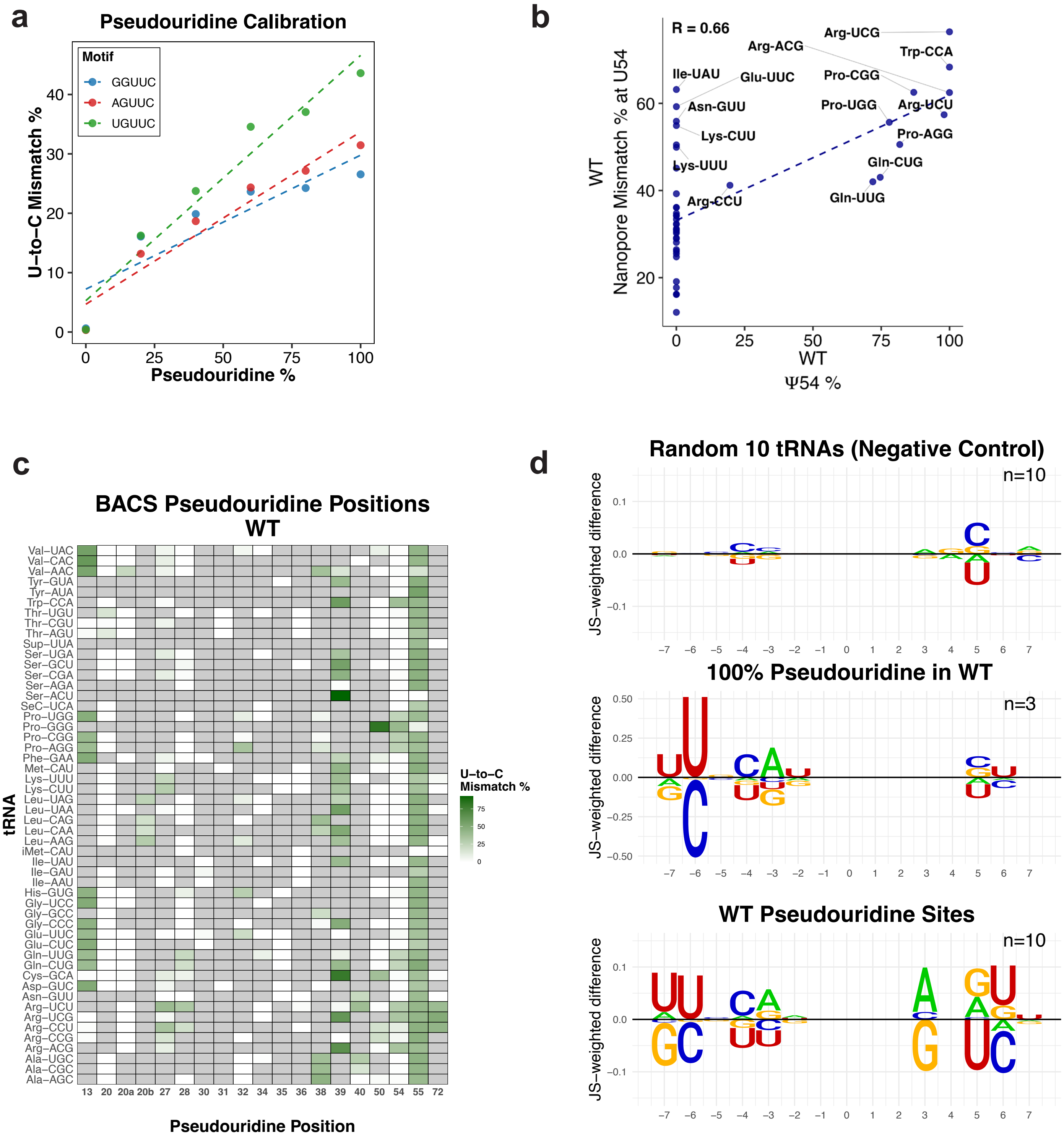

### Supplemental Figure 3

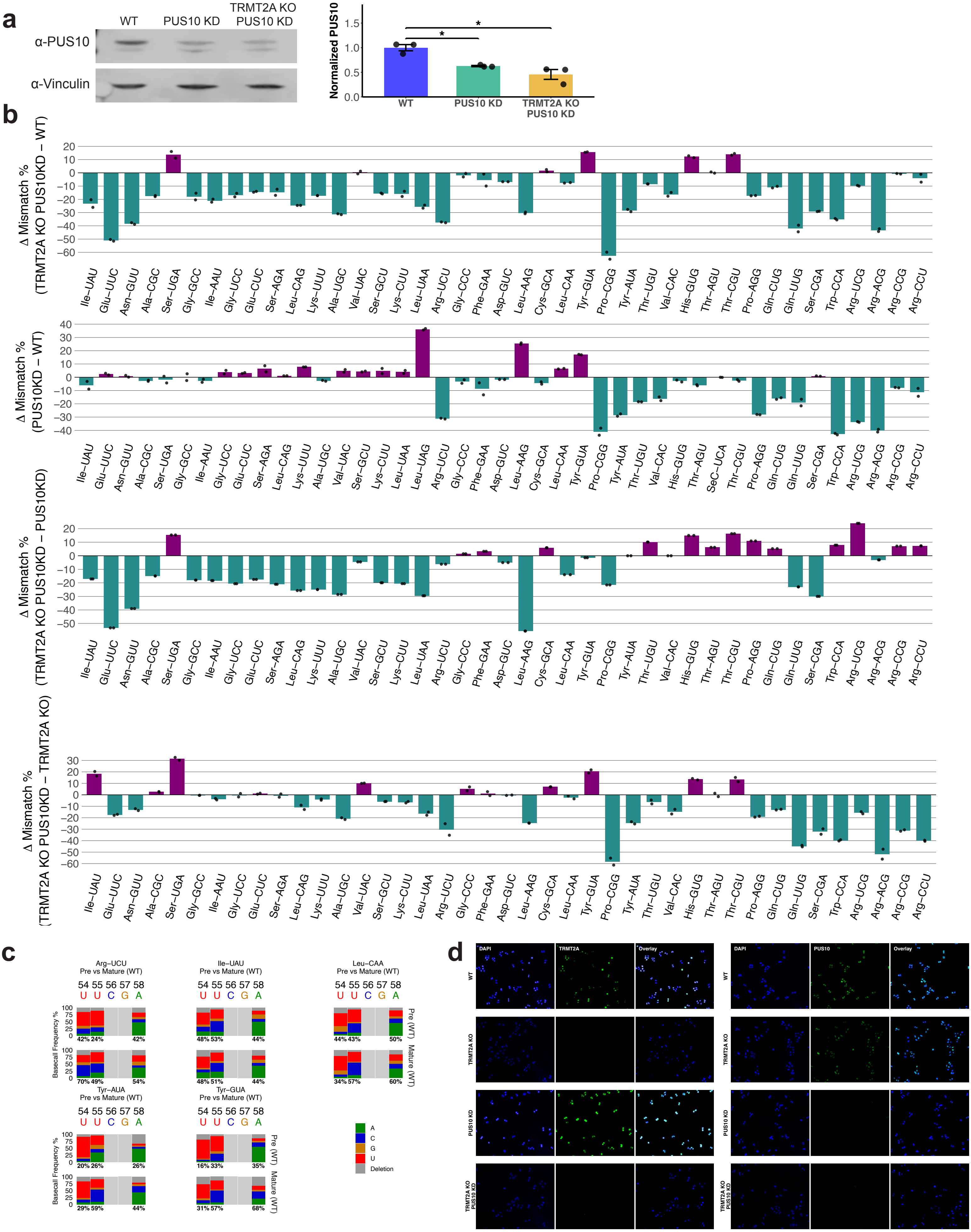

### Supplemental Figure 4

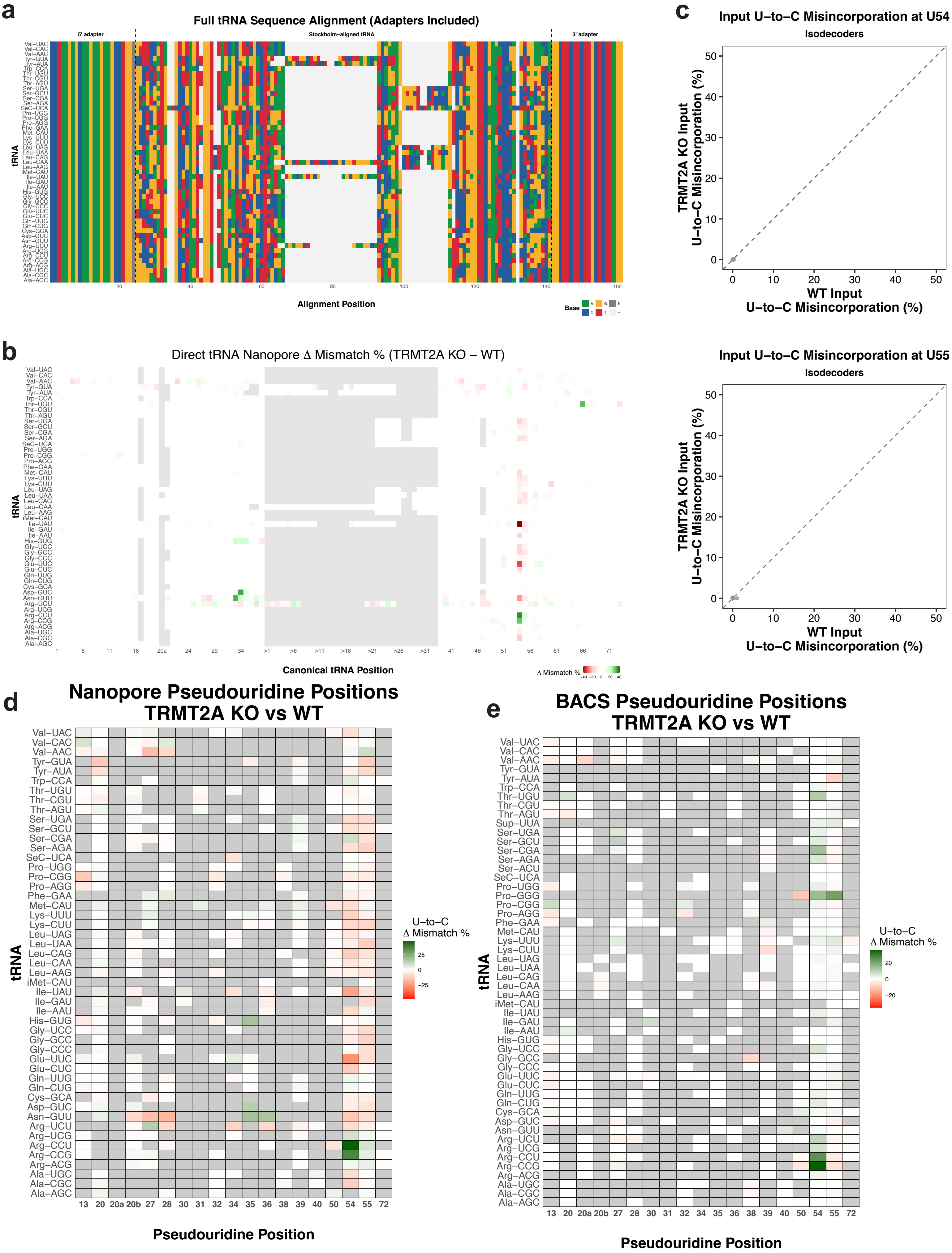

### Supplemental Figure 5

**a**

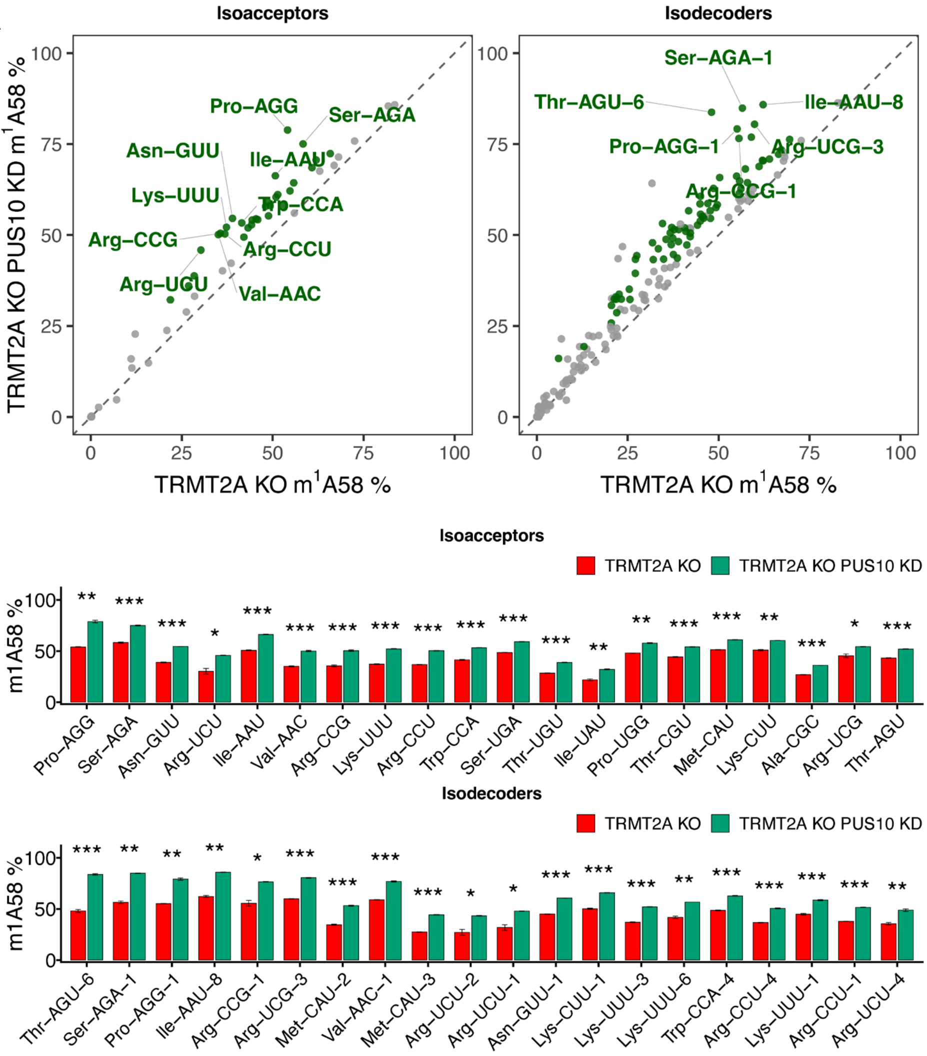


**b**

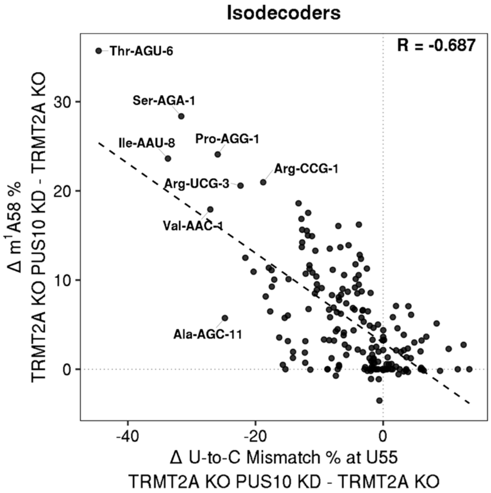


**c**

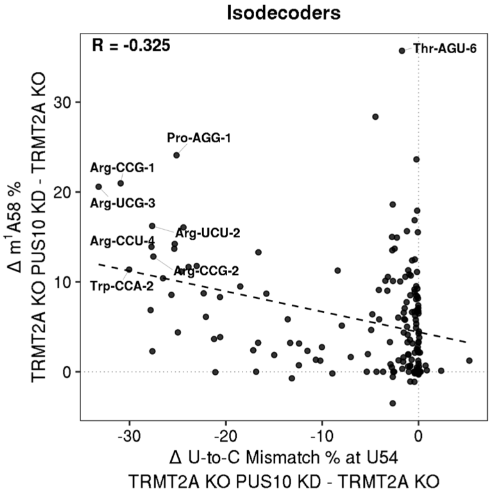

### Supplemental Figure 6

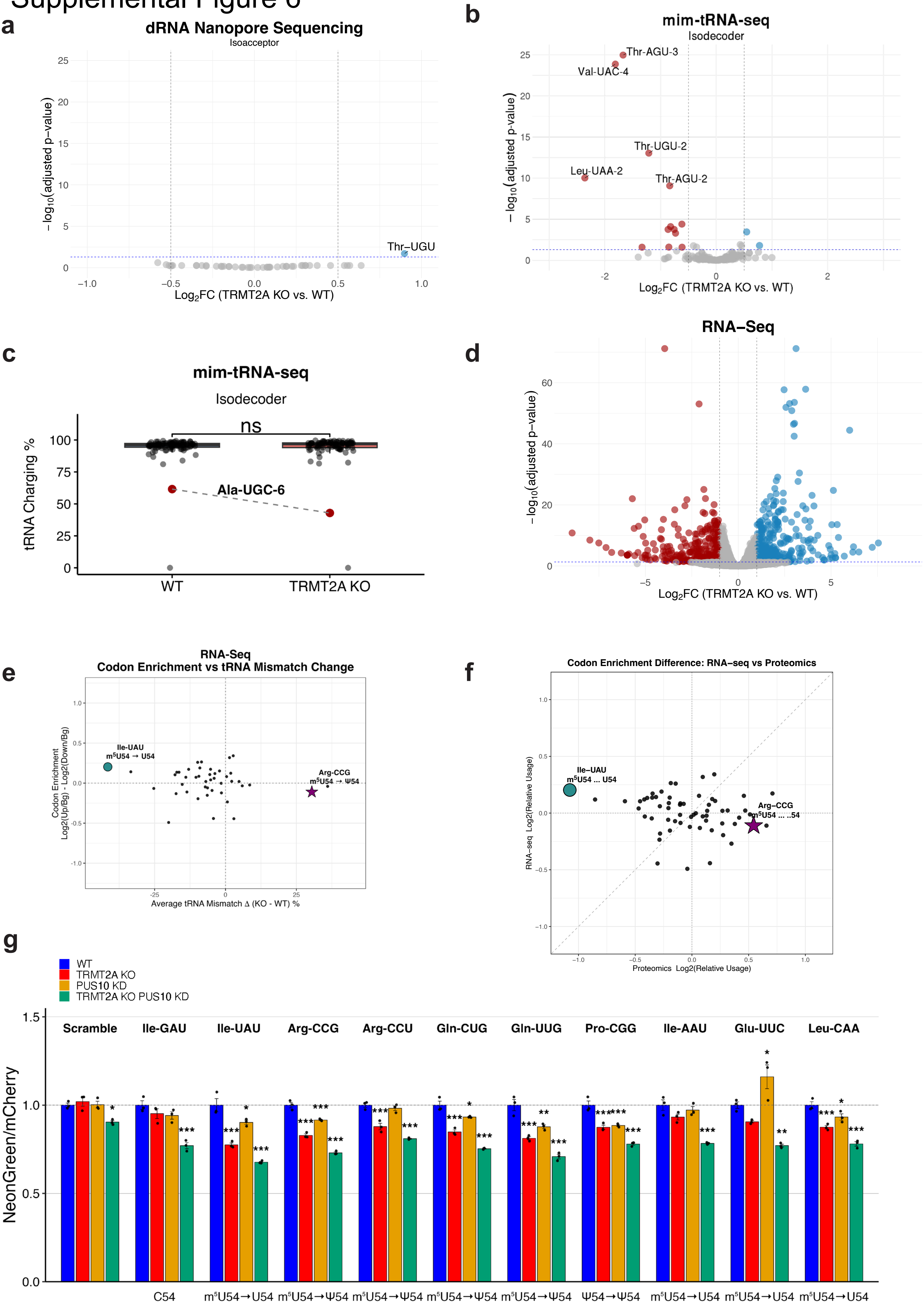

### Supplemental Figure 7

**a**

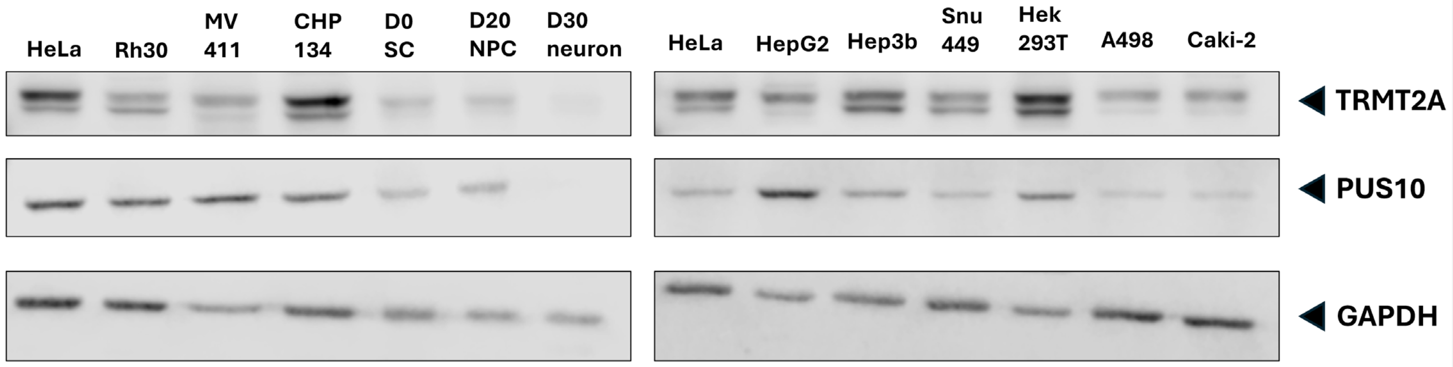
